# The intrinsically disordered RGG2 region reorganizes the RNA-binding interface of the FUS RNA recognition motif

**DOI:** 10.64898/2026.12.28.777215

**Authors:** Karim Malekzadeh, Kosar Rahimi, Ayush Gupta, Gül H. Zerze

**Affiliations:** Department of Chemical and Biomolecular Engineering, University of Houston, Houston, Texas 77204, USA; Welch Center for Advanced Bioactive Materials Crystallization, University of Houston, 4226 Martin Luther King Blvd, Houston, TX 77204, USA; Department of Chemistry, University of Houston, 3585 Cullen Blvd., Houston, TX 77204, USA

## Abstract

Fused in sarcoma (FUS) is a multifunctional RNA-binding protein involved in transcription, pre-mRNA splicing, and RNA transport, and disruption of its localization, assembly, and RNA interactions is associated with neurodegenerative diseases, including amyotrophic lateral sclerosis and frontotemporal dementia. FUS recognizes RNA through the combined action of folded RNA-binding domains and intrinsically disordered arginine–glycine–glycine (RGG)-rich regions, but how these structurally distinct elements cooperate remains poorly understood. Here, we used enhanced-sampling atomistic simulations to resolve the coupled RNA folding and protein–RNA association free-energy landscapes of the FUS RNA-recognition motif (RRM) and neighboring RGG2 region bound to stem-loop 3 (SL3) of U1 snRNA. Comparison of free RNA, RRM–RNA, and RRM–RGG2–RNA systems shows that the RGG2 region substantially stabilizes the bound ensemble through a distributed, multivalent network of arginine–RNA interactions rather than forming a single persistent binding interface. RGG2 also reorganizes the binding interface: the bound ensemble comprises multiple substantially populated geometries in which the RRM and RGG2 redistribute their contacts among the RNA stem and loop. Despite its pronounced effect on association, RGG2 does not measurably alter the RNA stem-folding free-energy landscape. These results reveal how a folded RRM and a structurally disordered RGG region cooperate in RNA binding: the RRM maintains specific recognition contacts, whereas RGG2 enhances association by expanding the ensemble of bindable interfaces.

## INTRODUCTION

Fused in sarcoma (FUS) is an abundant, predominantly nuclear RNA-binding protein of the FET family that participates in transcription, pre-mRNA splicing, and RNA transport (1, 2). Disruption of FUS function is associated with neurodegenerative diseases, most prominently amyotrophic lateral sclerosis (ALS) and frontotemporal dementia (FTD). Disease-associated mutations frequently impair the nuclear localization of FUS, leading to its accumulation in the cytoplasm and incorporation into pathological inclusions (3, 4, 5). RNA binding is functionally important in this process: mutating RNA-binding residues suppresses FUS-associated neurodegeneration in a disease model (6). Understanding how FUS recognizes RNA is therefore important both for defining its physiological function and for determining how its RNA interactions become disrupted in disease.

FUS is a 526-residue multidomain protein comprising an N-terminal low-complexity domain, three disordered arginine–glycine–glycine-rich regions (RGG1–RGG3), an RNA-recognition motif (RRM), a zinc-finger domain (ZnF), and a C-terminal nuclear localization signal (Fig. 1A). The low-complexity domain contributes to phase separation and aggregation, and RNA recognition mainly involves the combined action of the RRM, ZnF, and RGG regions (7, 8, 9). These RNA-binding elements make distinct contributions. The isolated RRM and ZnF bind RNA weakly or show no detectable binding under conditions in which the RGG regions retain measurable affinity. Coupling an RGG region with a neighboring folded domain produces substantially stronger binding, with affinities close to that of full-length FUS, demonstrating cooperation between the folded and disordered elements (8, 9, 10). The RGG regions exhibit degenerate rather than strict sequence specificity: their arginine side chains interact with RNA through electrostatic interactions, hydrogen bonding, and stacking, allowing affinity to emerge from multiple individually weak and partially redundant contacts (10).

**Figure 1.**
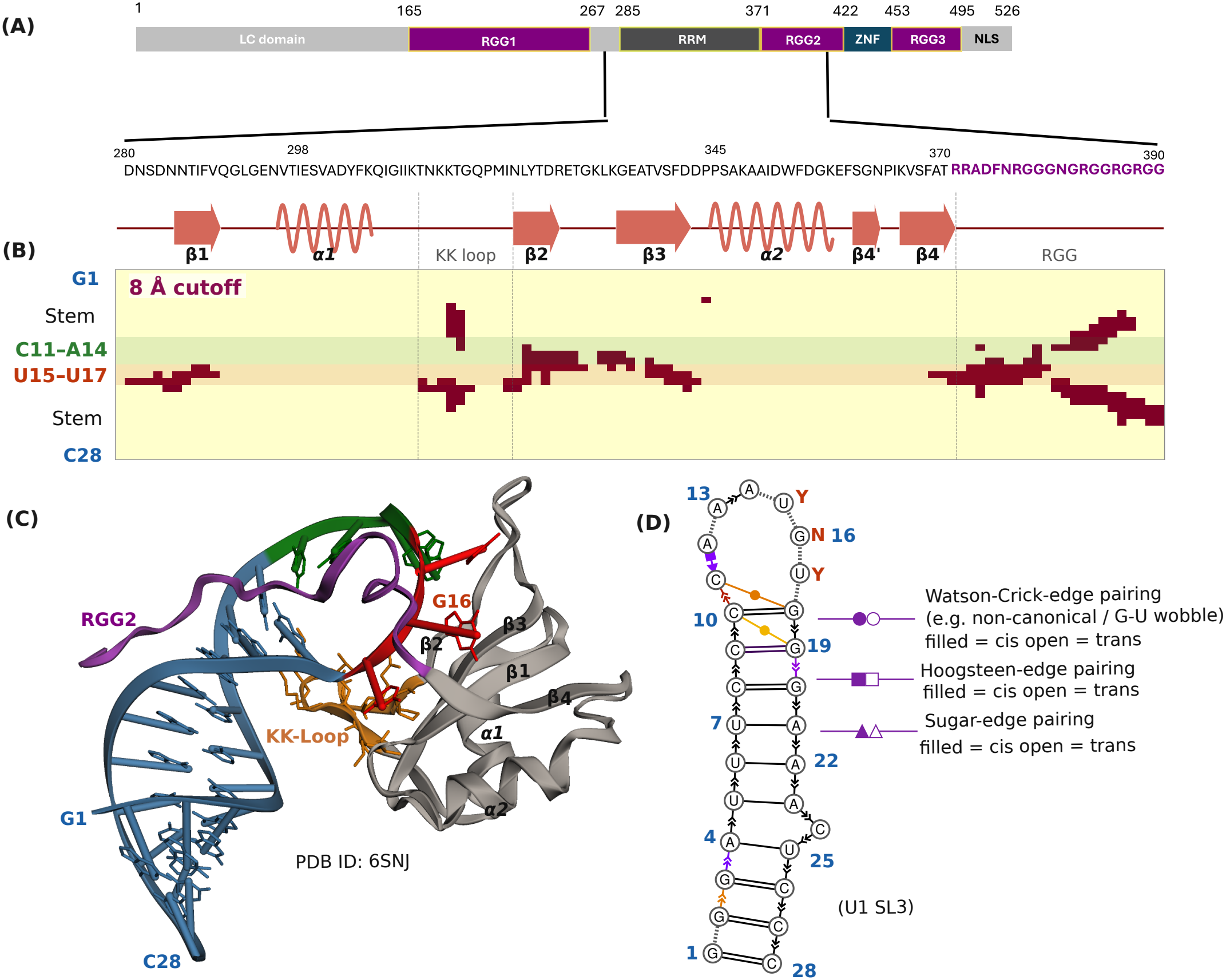
Structures of the FUS and FUS RRM–RGG2 complex with U1 snRNA stem-loop 3 (SL3). (A) Domain organization of full-length FUS and sequence of the RRM–RGG2 construct studied here (residues 280–390), with the RRM secondary-structure elements and RGG2 region illustrated. (B) Protein–RNA intermolecular contact map calculated from the reference structure (PDB ID: 6SNJ) using an 8 Å heavy-atom distance cutoff. Protein residues are shown along the horizontal axis and RNA nucleotides along the vertical axis. The RNA is divided into the stem, the 5^′^ segment of the loop (C11–A14, green), and the 3^′^ segment of the loop containing the YNY recognition motif (U15–U17, red). (C) Structure of the RRM–RGG2–SL3 complex (PDB ID: 6SNJ). The RRM excluding the KK-loop is shown in gray, the KK-loop in orange, and RGG2 in purple. The RNA stem is shown in blue, the 5^′^ segment of the loop in green, and the 3^′^ segment in red. (D) Secondary structure of U1 SL3, annotated according to the Leontis–Westhof classification of RNA base-pairing interactions.

RRMs commonly contain two conserved ribonucleoprotein sequence motifs, termed RNP1 and RNP2, located on the *β*3 and *β*1 strands, respectively. In the most frequently observed binding mode, aromatic residues within these motifs stack with exposed bases as single-stranded RNA lies across the surface of the *β*-sheets; additional contacts involving the *β*-sheet, connecting loops, and terminal regions determine affinity and sequence specificity (11, 12). The FUS RRM retains the characteristic RRM core fold but contains several distinguishing features, including a noncanonical RNP1 sequence, an additional short *β*4^′^ strand adjacent to *β*4, and an unusually long, lysine-rich *α*1–*β*2 loop termed the “KK-loop” (13, 14). Several aromatic residues that commonly mediate base stacking in other RRMs are absent from the FUS RRM’s RNP1, while the positively charged KK-loop contributes directly to nucleic-acid binding through electrostatic interactions (8, 13).

These features enable the FUS RRM to recognize stem-loop RNAs through a combination of sequence- and shape-dependent interactions. In the available solution structures, the *β*-sheet surface contacts a short YNY motif in the 3^′^ segment of the RNA loop, where Y and N denote a pyrimidine and any nucleotide, respectively, while the KK-loop inserts into the major groove of the adjacent RNA stem (Fig. 1C,D) (8, 9). In the FUS RRM–RGG2 complex with stem-loop 3 (SL3) of U1 snRNA, RGG2 contacts the opposing minor groove. The *β*-sheet, KK-loop, and RGG2 region therefore engage distinct surfaces of the same RNA. This complex, deposited as PDB ID: 6SNJ, provides the structural reference for the present study (Fig. 1C). U1 snRNA has been identified as a major physiological FUS target, with recognition mediated primarily through SL3 (9).

The solution structure of the RRM–RGG2–SL3 complex (PDB ID: 6SNJ) establishes the principal contacts within one experimentally supported arrangement, but it does not determine the thermodynamic populations of alternative bound geometries or how protein association is coupled to RNA folding. During calculation of the 6SNJ NMR ensemble, base-pairing and loose sugar-pucker restraints were applied to the double-stranded region of the RNA, and intermolecular nuclear Overhauser effects involving the C-terminal RGG region were implemented as restraints because of substantial overlap among its arginine and glycine resonances (9). Enhanced-sampling molecular dynamics (MD) simulations can complement these structural measurements by resolving conformational fluctuations and thermodynamic ensembles (15, 16, 17). Previous simulations have shown that residues spanning the boundary between the RRM and RGG2 contribute strongly to RNA binding (18), revealed conformational heterogeneity and reversible base rearrangements within the RRM-bound RNA loop (19), and implicated concerted motion of the KK-loop in RNA recognition (20). Nevertheless, it remained unclear how RGG2 changes the free-energy landscape of protein–RNA association and redistributes intermolecular contacts between the RRM, RGG2, and RNA. In particular, it was unknown whether the structurally disordered RGG2 region simply contributes additional RNA contacts and stabilizes one dominant bound geometry or fundamentally reorganizes the binding interface of the neighboring RRM, and whether its contribution to binding alters the RNA stem-folding landscape.

Here, we use multithermal–multiumbrella on-the-fly probability enhanced sampling (MM-OPES) (21, 22) to resolve the coupled free-energy landscapes of U1 SL3 folding and association with the FUS RRM–RGG2 module. Building on our previous comparison of the folding landscapes and interaction networks of the isolated RRM and RRM–RGG2 (14), we examine three molecular systems: isolated RNA, RRM–RNA, and RRM–RGG2–RNA. We show that RGG2 substantially stabilizes the bound ensemble through a distributed network of arginine–RNA interactions and reorganizes the binding interface into multiple geometries of significant stability. Across this ensemble, the RRM and RGG2 redistribute their contacts with RNA rather than retaining fixed interaction points/contacts. Despite this pronounced effect on protein–RNA association, neither the RRM alone nor RRM–RGG2 together measurably alters the folding free-energy landscape of the RNA stem. Together, these results show that RGG2 creates a multivalent and structurally heterogeneous FUS–RNA interface while leaving the underlying RNA stem-folding equilibrium largely unchanged.

## SIMULATION METHODS

### System preparation and force fields

Initial coordinates were derived from the first conformer deposited in the NMR Protein Data Bank (PDB) entry of the FUS RRM–RGG2 complex with U1 snRNA stem-loop 3 (SL3; PDB ID: 6SNJ). Three systems were constructed: free SL3 RNA, the RRM–RNA complex, and the RRM–RGG2–RNA complex. The RNA was modeled using the DESRES RNA force field developed by Tan et al. (23), implemented with the force-field library files provided by Kuhrova et al. (24). The protein was represented with a99SB-disp (25), and all systems were solvated with the TIP4P-D water model (25). The a99SB-disp force field was developed to provide a balanced description of folded and intrinsically disordered protein states, and this protein–RNA force-field combination has previously been evaluated for systems containing both structured and disordered regions of FUS (26).

Each system was placed in a truncated-octahedral simulation box and solvated in TIP4P-D water. Sodium counterions were added to neutralize the net charge, followed by additional Na^+^ and Cl^−^ ions to obtain a nominal NaCl concentration of 150 mM. Initial topologies and coordinate files were generated using AmberTools (27) and subsequently converted to a format compatible with GROMACS using `amb2gmx.pl` (28).

### Enhanced sampling protocol

Conformational sampling was performed using on-the-fly probability enhanced sampling (OPES) (29), specifically the multithermal–multiumbrella implementation of OPES (MM-OPES) as we previously applied to nucleic-acid folding (22). MM-OPES constructs a generalized-ensemble target distribution that expands sampling simultaneously in potential energy and in selected collective variables (21). The multithermal component samples the potential-energy range corresponding to a specified temperature interval, whereas the multiumbrella component promotes exploration of selected structural coordinates. Additional details of the target distributions and biasing parameters are provided in the SI Text.

We used the fraction of native contacts, *Q*, as the structural coordinate for RNA folding, consistent with its previous application to RNA and DNA folding landscapes (30, 31, 32). The RNA coordinate, *Q*_RNA_, was defined using native contacts within the U1 SL3 stem, with the 6SNJ structure as the reference; contacts involving the RNA loop were excluded from this definition (Eq S1). For simulations containing protein, the protein–RNA center-of-mass distance, *d*_COM_, was included as a second coordinate to enhance transitions between associated and dissociated configurations. The use of a protein–RNA separation coordinate is consistent with previous enhanced-sampling simulations of RNA association with the FUS RRM (20). Joint multiumbrella expansions were applied to *Q*_RNA_ and *d*_COM_, following our previous optimization of MM-OPES for RNA systems (33).

Three molecular systems were simulated (Table 1). For free RNA, only *Q*_RNA_ was included in the multiumbrella expansion. For the RRM–RNA and RRM–RGG2–RNA systems, both *Q*_RNA_ and *d*_COM_ were enhanced. The protein constructs comprised residues 280–369 for RRM–RNA and residues 280–390 for RRM–RGG2–RNA. In both protein-containing systems, the folded RRM was maintained by restraining its native-contact fraction to *Q*_RRM_ ≥ 0.95 with a harmonic lower-wall potential acting on *Q*_RRM_ at 0.95 with a force constant of 40000 kJ mol^−1^.

**Table 1.** Summary of MM-OPES simulations.

| Simulation | Order parameter(s) | Restraint | Walkers | Temp. range / run T | Sim. time |
|---|---|---|---|---|---|
| Isolated RNA | *Q*<sub>RNA</sub> | none | 8 | 300–480 K; 390 K | 2957 ns/walker |
| RRM–RNA | *Q*<sub>RNA</sub>, *d*<sub>COM</sub> | RRM (*Q*<sub>RRM</sub> ≥ 0.95) | 16 | 300–480 K; 390 K | 2704 ns/walker |
| RRM–RGG2–RNA | *Q*<sub>RNA</sub>, *d*<sub>COM</sub> | RRM (*Q*<sub>RRM</sub> ≥ 0.95) | 16 | 300–480 K; 390 K | 2645 ns/walker |

All walkers were propagated at *T*_run_ = 390 K, while the multithermal target distribution covered 300–480 K. We previously found that this run temperature provides efficient diffusion across the targeted temperature range for RNA systems (33).

Each system was sampled using a multiple-walker implementation (34). Walkers sampling the same system shared and updated a common bias potential, thereby contributing collectively to the construction of the target distribution and estimation of the free-energy landscape. All simulations were performed using GROMACS 2021.4 (35, 36, 37) patched with PLUMED 2.8 (38, 39).

### Analysis

The first 200 ns of each walker were excluded as equilibration. The remaining configurations were reweighted to reconstruct canonical free-energy surfaces at 310 K by removing the MM-OPES bias (Eq. S2; see *Free-Energy Surface Calculation* in the SI). For every one- or two-dimensional probability distribution containing the protein–RNA center-of-mass distance, *d*_COM_, the spherical-coordinate Jacobian was removed (Eq. S6). The zero of each one-dimensional protein–RNA potential of mean force was set to the unbound plateau at *d*_COM_ = 5.0 nm.

The overlap between the MM-OPES ensemble and the canonical ensemble at each target temperature was quantified using the reweighting effective sample size (ESS; Eq. S7) (40). The relative ESS at 310 K exceeded 0.2% for all three simulations (Fig. S2).

Structural clustering was performed using the GROMOS algorithm (41), based on pairwise RMSDs calculated over backbone heavy atoms. An RMSD cutoff of 0.35 nm was used for the RNA-only simulation. For the two protein–RNA systems, clustering was performed using the RRM and RNA, with the RGG2 region excluded from the RRM–RGG2–RNA system, and an RMSD cutoff of 0.60 nm was used. The cutoffs were selected from a sensitivity analysis over a range of RMSD values (Fig. S1).

RNA base pairing and stacking interactions were annotated directly from the all-atom trajectories using Barnaba (42). Representative structures were processed using MDTraj (43) and rendered as colour-coded structural overlays using py3Dmol (44).

## RESULTS

### RGG2 stabilizes the bound ensemble without altering the SL3 stem-folding landscape

We first asked whether protein binding changes the folding thermodynamics of the U1 snRNA SL3 stem. Unbiased free-energy profiles at 310 K were reconstructed for the isolated RNA, the RRM–RNA system, and the RRM–RGG2–RNA system by reweighting the corresponding MM-OPES simulations. All three *F* (*Q*_RNA_) profiles have their minimum at *Q*_RNA_ ≥ 0.9 and are nearly superimposable within their statistical uncertainties (Fig. 2D and Fig. 2A-C). Thus, neither the RRM alone nor the RRM–RGG2 construct measurably changes the relative stability of the native SL3 stem fold over the sampled range of *Q*_RNA_.

**Figure 2.**
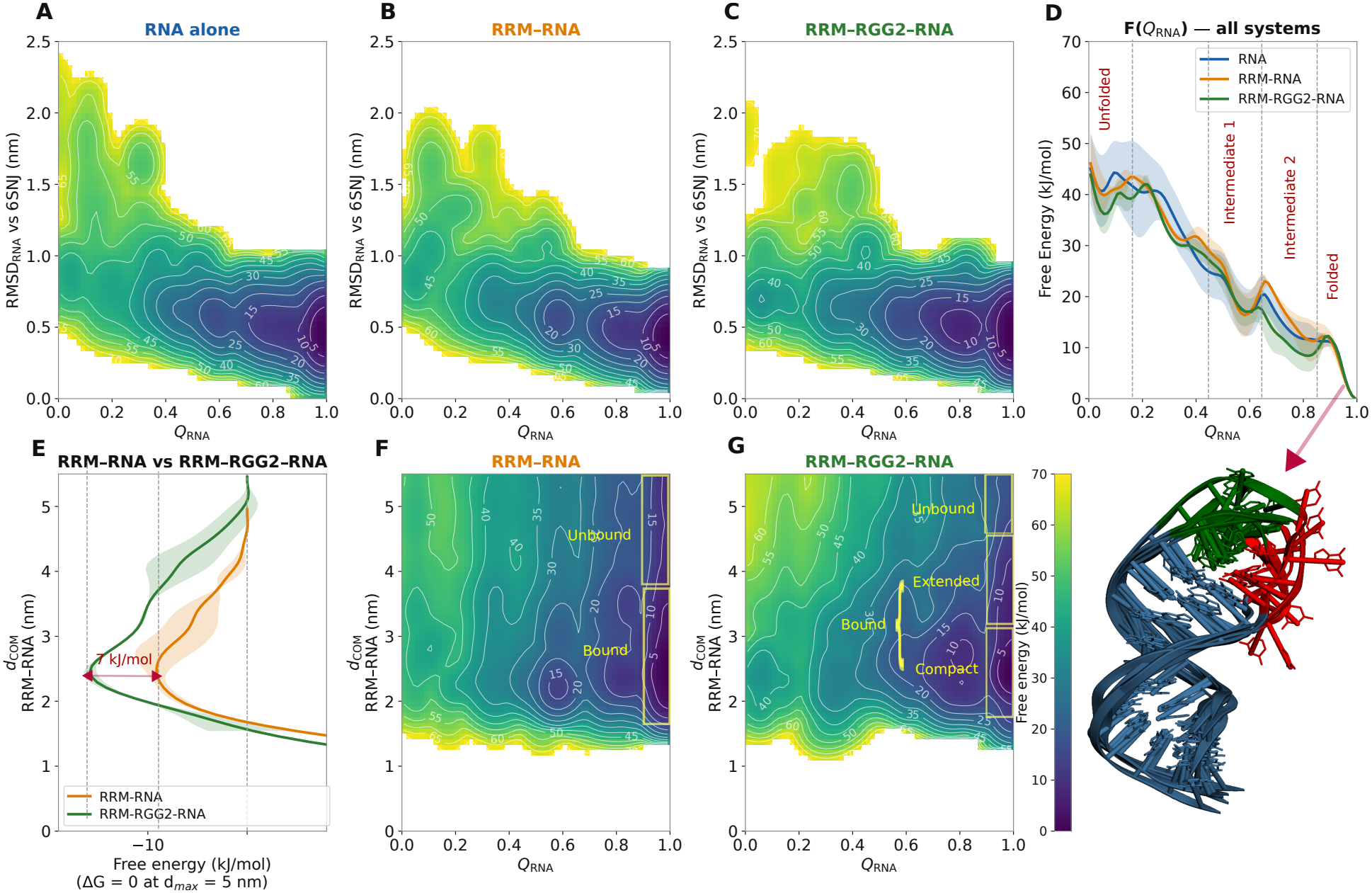
The RNA hairpin retains the same folding free energy landscape upon protein binding, while RGG2 deepens the bound free-energy well in the binding free energy landscape (310 K reweighted). (A–C). RNA-folding free-energy surfaces *F* (*Q*_RNA_, RMSD_RNA_), with RMSD computed against the common 6SNJ reference structure, for **(A)** free RNA, **(B)** RRM–RNA, and **(C)** RRM–RGG2–RNA (RRM restrained). All three systems retain a single global minimum at high *Q*_RNA_(≥0.9) and low RMSD (≈0.3–0.7 nm). **(D)** One-dimensional free-energy profiles *F* (*Q*_RNA_) for all three systems, shown alongside a superposition of the folded structures from the three simulations on the native structure. Vertical dashed lines mark the boundaries of the folding states (Unfolded, Intermediate 1, Intermediate 2, Folded); shaded bands show the statistical uncertainty for each simulation. **(E)** One-dimensional protein–RNA binding free energy landscape (Δ*G*(*d*)) projected on the center-of-mass distance *d*_COM_ (overlaid at Δ*G* = 0 at *d*_COM_ = 5 nm) for RRM–RNA (orange) and RRM–RGG2–RNA (green), yielding to ΔΔ*G* ≈ −7 kJ mol^−1^ for the RGG2 enhancement. **(F,G)** Two-dimensional surfaces *F* (*Q*_RNA_, *d*_COM_) for **(F)** RRM–RNA and **(G)** RRM–RGG2–RNA, resolving the coupling between RNA folding and protein–RNA distance; the bound, tight, staging, and unbound *d*_COM_-ranges are annotated on each panel.

Protein association was instead strongly affected by RGG2. The protein–RNA binding free energies are referenced to the unbound plateau at *d*_COM_ = 5.0 nm (Fig. 2E) and they show that the minimum of the RRM–RGG2–RNA profile lies approximately 7 kJ mol^−1^ below that of RRM–RNA, indicating that RGG2 stabilizes the bound ensemble relative to the separated state.

The two-dimensional surfaces *F* (*Q*_RNA_,*d*_COM_) further illustrate that this stabilization is not accompanied by a detectable shift in stem folding (Fig. 2F,G). The RRM–RNA system contains a broad bound basin over *d*_COM_ ≈ 1.5–3.5 nm and an unbound region at larger separation. In the presence of RGG2, the bound ensemble separates into a compact-bound basin at *d*_COM_ ≈ 1.5–3 nm and an extended-bound basin at *d*_COM_ ≈ 3–4.5 nm. We note that we define “extended-bound” and “compact-bound” basins solely based protein–RNA separation. Both contain protein–RNA contacts; the names describe the relative positions of protein and RNA, not their internal conformations. Both basins occur predominantly at high *Q*_RNA_, and state-resolved contact maps confirm that protein–RNA contacts remain present in each. Analysis of all sub-trajectories that begin in the compact-bound state and end in the unbound state (Fig. S4) shows that the majority of transitions (56 out of 66) pass through the extended-bound state, making it an essential intermediate between the compact-bound and unbound states.

### RGG2 determines how protein binding remodels the loop and open terminus of SL3

Because *Q*_RNA_ counts only native stem pairs, the unchanged folding landscape (Fig. 2D) does not exclude effects of the protein on the loop or on non-native pairing. We therefore first used the isolated RNA to identify which SL3 nucleotides lie outside native stem pairs along *Q*_RNA_, and then compared each protein-bound ensemble with it at matched *Q*_RNA_ (Figs. 3 and 4). In the folded basin (*Q*_RNA_ ≥ 0.9), all ten native base pairs are populated (probabilities 0.76–0.91; Table S1) and C24 remains predominantly unpaired, reproducing the bulge of 6SNJ without the base-pairing restraints used to calculate that structure (Figs. 1D and 3D). The loop, by contrast, is the most mobile region of the folded hairpin (Fig. S3), and after stem superposition the loop of the most populated folded cluster deviates by 8.8 Å from its conformation in 6SNJ. The bound loop geometry is therefore not the predominant conformation of free SL3, implying that binding either selects it from a minor population or induces it.

**Figure 3.**
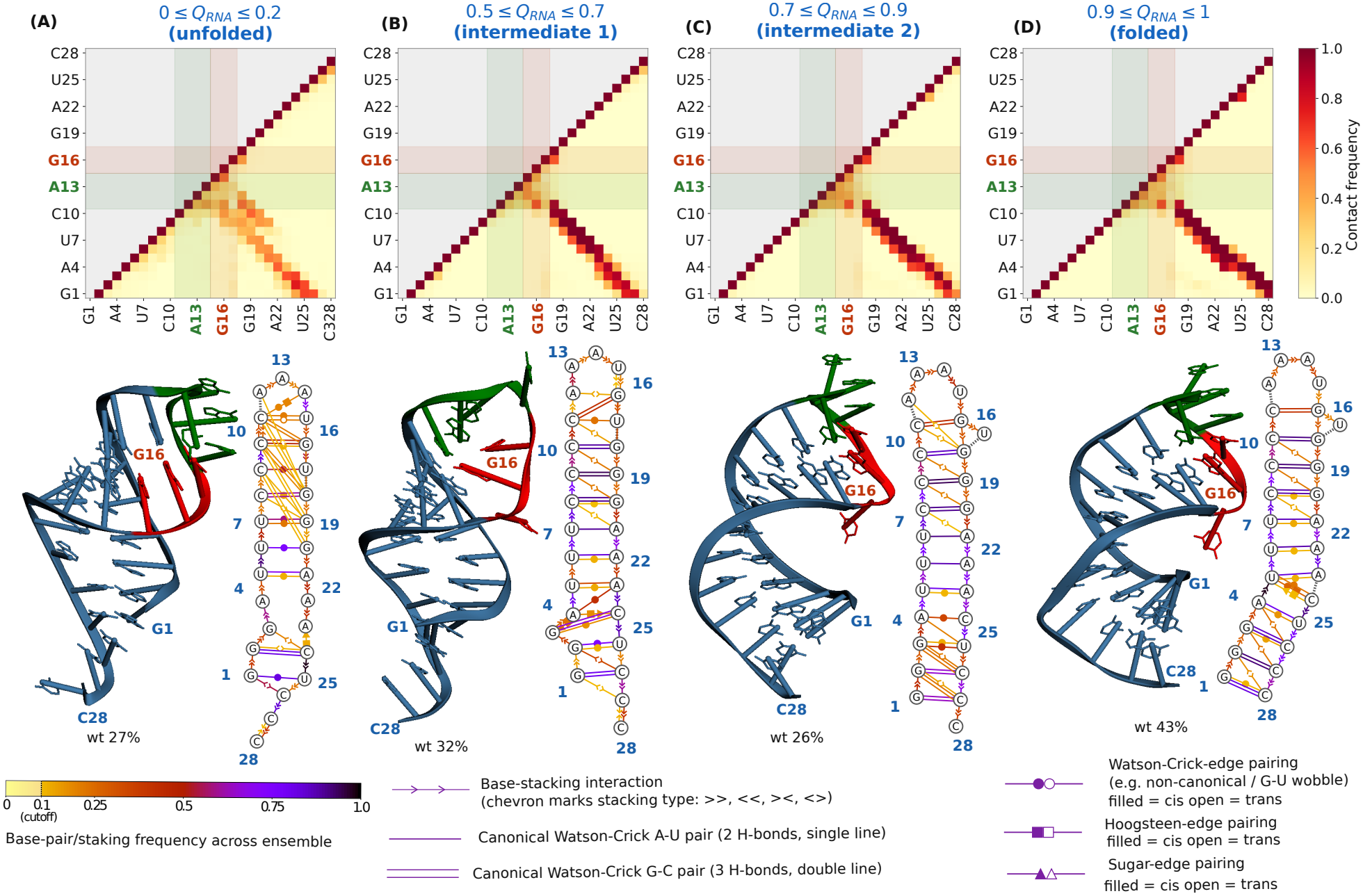
The analysis RNA folding from unfolded to folded states, resolved by native-contact fraction (Q). (A–D). Intramolecular (nucleotide-nucleotide) contact-frequency maps (5 Å heavy-atom cutoff) for the RNA in each of four Q basins spanning the unfolded-to-folded transition: (A) 0 ≤ *Q*_*RNA*_ ≤ 0.2(unfolded), (B) 0.5 ≤ *Q*_*RNA*_ ≤ 0.7 (intermediate 1), (C) 0.7 ≤ *Q*_*RNA*_ ≤ 0.9 (intermediate 2), (D) 0.9 ≤ *Q*_*RNA*_ ≤ 1 (folded). Axis labels mark every third nucleotide, with the C11–U17 loop boundary (A13, G16) highlighted. **Below each heatmap:** a representative 3D structure of that state’s single most-populated cluster (weighted population, wt%, given below each structure; stem nucleaotides 1–10/18–28 colored blue, loop nucleotides C11–A14 green and U15–U17 red, with G16 highlighted in red on the backbone) alongside the corresponding secondary-structure diagram obtained via `barnaba` (42) — base-pair/stacking symbols colored by their frequency of occurrence across the ensemble. **Bottom:** shared legend giving the contact-frequency/base-pair-frequency color scale (with the 0.1 occurrence cutoff below which `barnaba` does not draw an interaction) and the Leontis–Westhof base-pairing (45) symbol key (Watson-Crick/Hoogsteen/Sugar edges as circle/square/triangle; filled = cis, open = trans).

Ordering the basins by *Q*_RNA_ shows that native pairing is lost by fraying from the free end of the stem toward the loop (Table S1). In intermediate 2 (0.7 ≤ *Q*_RNA_ ≤ 0.9) and intermediate 1 (0.5 ≤ *Q*_RNA_ ≤ 0.7), the four terminal pairs (G1:C28–A4:U25) are largely disrupted (probabilities ≤0.34 and ≤0.02, respectively), whereas the five loop-closing pairs (U6:A22–C10:G18) remain formed (0.80–0.92) and are lost only in the lowest-*Q*_RNA_ basin. Rather than simply fraying, the 5^′^ terminal strand uses the slack provided by the unpaired C24 to re-pair one nucleotide out of register in intermediate 2 and two nucleotides out of register in intermediate 1; unlike the native register, these populations are model predictions that remain to be tested experimentally. Free SL3 thus presents two sets of nucleotides outside native stem pairs: the loop in every state, and the stem terminus, unpaired or mispaired, in partially folded states. Unfolding therefore proceeds as a directional front by unziping from the terminal stem inward, with the loop-closing helix as the last element to open.

In the folded state, the protein leaves the paired stem unchanged: per-nucleotide fluctuations of residues 1–10 and 18–28 are similar in the free, RRM-bound, compact-bound and extended-bound ensembles (≈1–1.3 Å ; Fig. S5). The loop, in contrast, is remodeled in an RGG2-dependent manner (Fig. 4). The RRM alone disperses the internal contacts of the loop: the contact between C11 and G16 is lost and G16 instead forms weak contacts spread across A12–A14, with no change in loop fluctuations. With RGG2, loop fluctuations are damped (Fig. S5), and in the compact-bound state loop contacts become focused rather than dispersed, with G16–A12 and C11–U17 contacts gained relative to free SL3. In the extended-bound state, the internal loop contacts resemble those of free RNA, and A12–A14, which form no strong intramolecular contacts in free SL3, are instead contacted by the protein (see below).

**Figure 4.**
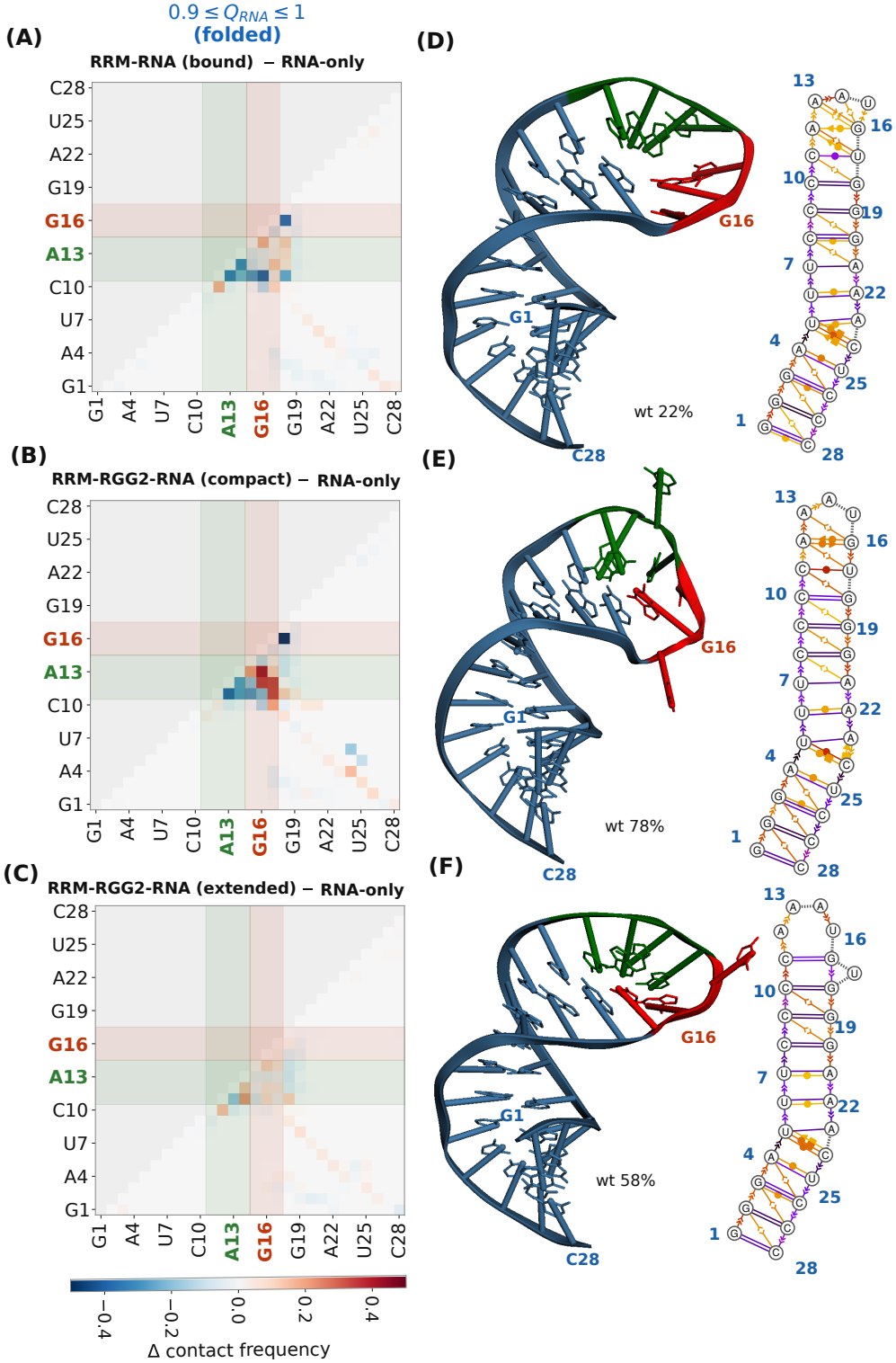
Protein engagement with RNA at the folded state (0.9 ≤ *Q*_RNA_ ≤ 1).(A–C) RNA–RNA contact-frequency differences (bound − free RNA-only) for RRM–RNA, RRM–RGG2–RNA compact-bound, and RRM–RGG2–RNA extended-bound, respectively. (D–F) For each system: a `barnaba` (42) secondary-structure diagram, alongside the 3D structure of the single rank-1 (most-populated) cluster medoid (stem, blue; C11–A14, green; U15-U17, red) with that cluster’s individual population indicated.

In the two-dimensional surfaces *F* (*Q*_RNA_,*d*_COM_), the bound region spans a broad range of *Q*_RNA_ (Fig. 2F,G), so the protein engages with partially folded as well as folded SL3, although partially folded states are sparsely populated at 310 K. In these states, the remodeling extends beyond the loop to the terminal stem, the least stably paired region of free SL3, and grows as the stem becomes less folded, from slight in intermediate 2 to more pronounced in intermediate 1 (Fig. S6; Table S3). Because these states are sparsely populated, we interpret this as a directional trend rather than a quantitative result. Thus, in both folded and partially folded states, protein binding acts mainly on the nucleotides of SL3 that lie outside native stem pairs; the contacts responsible are examined below.

### RGG2 generates multiple RRM–RNA binding geometries

We next examined whether the RGG2-dependent stabilization corresponds to reinforcement of a single binding geometry or to population of multiple arrangements. Protein–RNA contact maps and structural clustering reveal substantial structural heterogeneity in every bound ensemble (Fig. 5). For RRM–RNA (Fig. 5C), the two most populated clusters engage the loop-proximal region of the RNA through the KK-loop and adjacent RRM surface, whereas a less populated cluster resembles the experimental 6SNJ arrangement. The RRM therefore associates with SL3 through multiple orientations even in the absence of RGG2.

**Figure 5.**
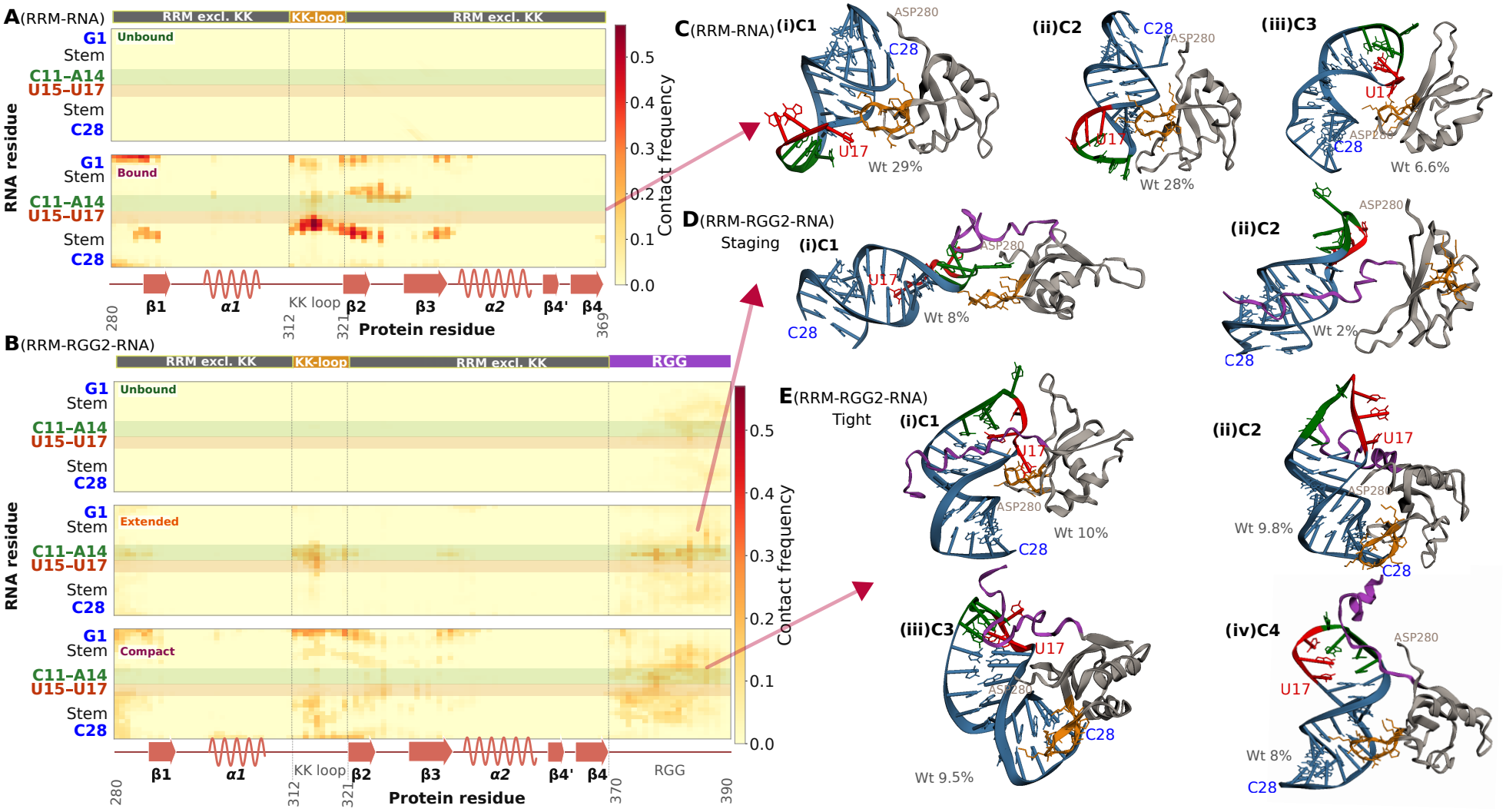
Protein–RNA contact patterns and representative bound geometries across binding states (8 Å cutoff). **(A)** Protein–RNA heavy-atom contact frequency for RRM–RNA in the unbound and bound states. **(B)** The same analysis for RRM–RGG2–RNA across its unbound, extended-bound, and compact-bound states. Rows group RNA nucleotides into the stem, the 5^′^ loop half (C11–A14), and the 3^′^ loop half (U15–U17); domain bars and the schematic below each map mark the protein segments. **(C–E)** Representative structures for each state, colored as: RNA stem blue, C11–A14 green, U15–U17 red; protein RRM excl.KK-loop grey, KK-loop orange, RGG2 purple. Below each structure is the population of that cluster within its state, and clusters are labelled C1, C2, C3, and C4 in order of decreasing population. **(C)** RRM–RNA: **(i)** C1 and **(ii)** C2, the two most populated clusters, both showing the contacts between the minor groove of RNA through nucleotides 17 to 21 of RNA; and the *β*2 and KK-loop of the RRM. And **(iii)** C3, a near-native configuration (0.60 nm to 6SNJ). **(D)** RRM–RGG2–RNA extended-bound: **(i)** C1, in which RGG2 and the KK-loop jointly contact C11–A14 from opposite sides; **(ii)** C2, in which the tail instead lies along the stem duplex. **(E)** RRM–RGG2–RNA tight: **(i)** C1, a near-native configuration (0.63 nm to 6SNJ). **(ii)** C2 (1.46 nm), **(iii)** C3 (1.18 nm), and **(iv)** C4 (1.38 nm), in which RRM–stem contact predominates and RGG2 rather than the RRM engages the loop. RMSD values are computed over protein residues 280–369 and RNA heavy atoms after superposition onto 6SNJ.

In the presence of RGG2, the compact-bound ensemble likewise lacks a predominant geometry. The geometry closest to 6SNJ is the most populated individual cluster, with an RRM–RNA RMSD of 0.63 nm, but it accounts only for approximately 10% of the ensemble. The next three clusters have similar populations of 9.8%, 9.5%, and 8.0%, while differing substantially from 6SNJ and from one another (RMSDs of 1.46, 1.18, and 1.38 nm, respectively; Fig. 5E). In these alternative arrangements, RRM engages the stem while RGG2 contacts the RNA loop, reversing the regional division of contacts found in the near-native arrangement.

The extended-bound ensemble contains a different set of arrangements. In its most populated cluster, RGG2 and the KK-loop contact the C11–A14 segment of the RNA loop from opposing sides, whereas another populated cluster is held primarily through RGG2 contacts distributed along the stem (Fig. 5D). Importantly, RGG2 was excluded from the RMSD calculation used for clustering. The resulting cluster diversity therefore cannot be attributed simply to different conformations of a mobile RGG2 tail; it reflects changes in the relative arrangement of the folded RRM and the RNA. The experimentally determined 6SNJ-like geometry is consequently one member of a broader bound ensemble rather than a uniquely populated structure.

### RGG2 enlarges the protein–RNA interface by partially replacing RNA–RRM contacts

To identify the interactions associated with the RGG2-dependent stabilization, we resolved the ensemble-averaged protein–RNA contacts (8 Å heavy-atom cutoff) by protein elements—the RRM core (the RRM excluding the KK-loop), the KK-loop and RGG2—and by RNA elements—the stem, the 5^′^ half of the loop (C11–A14) and the 3^′^ half containing the YNY motif (U15–U17) (Fig. 6). Because each bound state comprises several geometries (Fig. 5), these contacts are population-weighted averages over them. The summed contact frequency (the average number of residue–nucleotide pairs in contact) rises from 52 in the RRM–RNA bound state to 70 in the compact-bound state, of which RGG2 accounts for 44% (Fig. 6D). RGG2 contributes more contacts than this net gain because about a quarter of the RRM contacts present without RGG2 are lost when RGG2 is present (Fig. 6D; Fig. S7). RGG2 therefore not only adds an independent RNA-binding surface but also partially replaces the RNA-binding interface of RRM, so the two elements, RRM and RGG2, bind as a coupled unit, in line with the cooperative binding of FUS RGG regions and folded domains observed experimentally (8, 9, 10).

**Figure 6.**
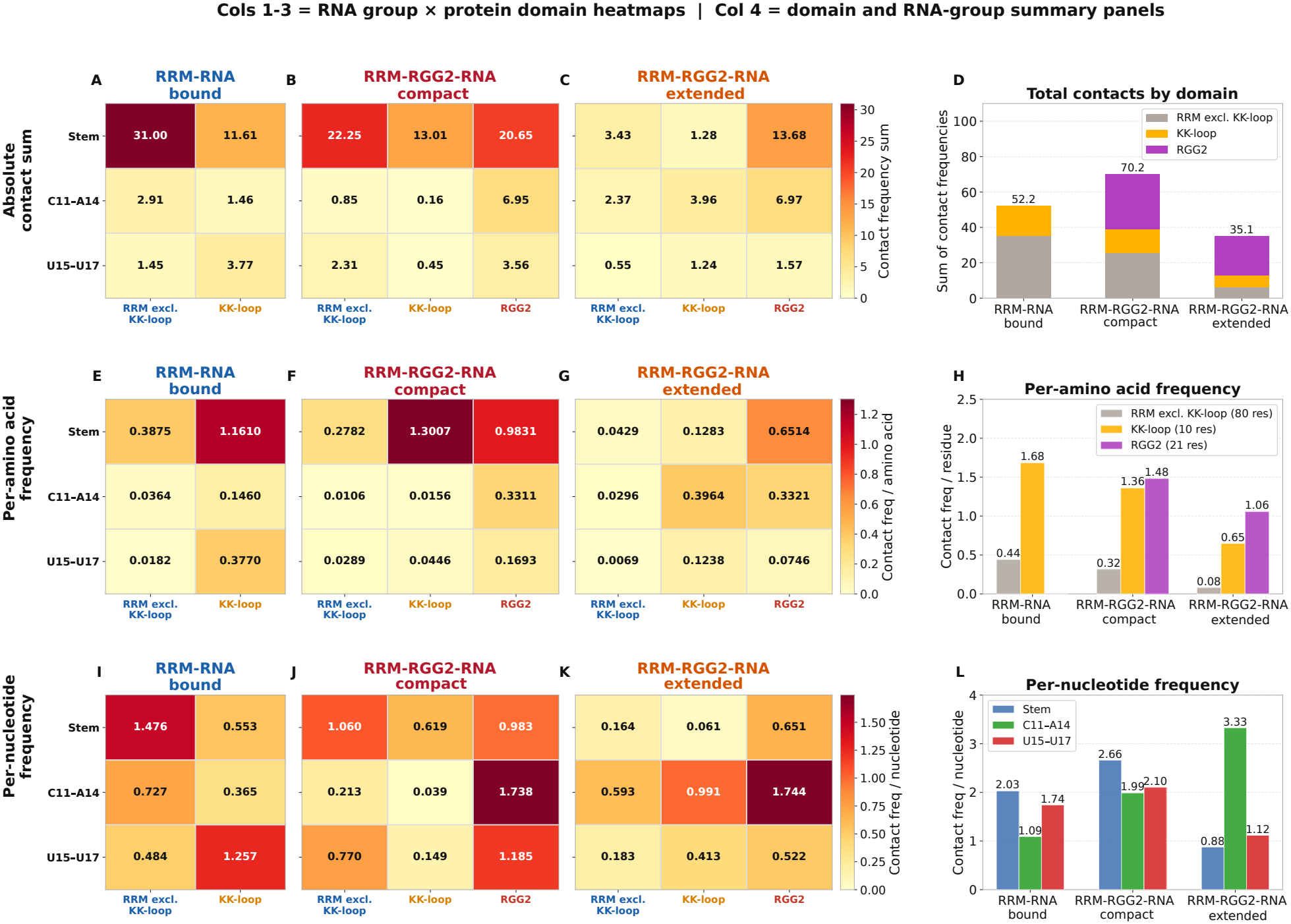
RGG2 remodels the protein-RNA interface. Contact (using 8 Å cutoff) frequency resolved jointly by protein elements (RRM excl. KK-loop, KK-loop, RGG) and RNA structural elements (stem, 5^′^ loop half C11–A14, 3^′^ loop half U15–U17), for the RRM–RNA bound state (**A,E,I**; *d*≈1.5–4 nm, *Q*_*RNA*_ ≥ 0.9), the RRM–RGG2–RNA compact-bound state (**B,F,J**; *d*≈1.5–2.5 nm, *Q*_*RNA*_ ≥ 0.9), and the RRM–RGG2–RNA extended-bound state (**C,G,K**; *d*≈2.5– 4 nm, *Q*_*RNA*_ ≥ 0.9). Rows show three normalizations, each with its own color scale: absolute contact sum (A–D), per-amino-acid frequency (E–H), and per-nucleotide frequency (I–L); column 4 summarizes each row across systems (**D** total contacts by domain, **H** per-amino acid contact frequency, **L** per-nucleotide contact frequency).

The RNA-binding interface replacement is region-specific (Fig. 6A,B). On the 5^′^ half of the loop, RRM contacts largely disappear, and RGG2 becomes the dominant binding interface. On the stem, RGG2 adds contacts while those of the RRM core decrease. On the YNY motif, total engagement changes little, but KK-loop contacts are replaced mainly by RGG2, whereas RRM-core contacts, which include the *β*-sheet readout surface, increase slightly. RGG2 thus takes over the contacts formed between RRM and 5^′^ half of the loop and part of the stem, while the RRM core’s engagement with the YNY motif, the site of sequence-specific recognition (8, 9), is retained. Per residue, the KK-loop remains the most contact-dense element of the RRM in every bound state, with Lys315 and Lys316 contributing most (Fig. 6H; Fig. S8), consistent with its established role in FUS RNA binding (8, 9, 13, 20). In the compact-bound state, its contacts shift from the loop toward the stem. Because the RRM fold was restrained, these patterns are conditional on its native geometry.

### RGG2 dominates the extended-bound interface while remaining disordered

The extended-bound state differs from the compact-bound state not only in the size of the interface but in which elements form it (Fig. 6D; Fig. S7). RGG2 accounts for about 63% of the extended-bound contacts, compared with 44% in the compact-bound state, and the RRM contributes substantially only in the compact-bound state. This is consistent with the extended-bound geometries described above, in which RGG2 binds either alone or together with the KK-loop (Fig. 5D). At larger protein–RNA separation, the interface is therefore formed predominantly by the disordered region.

Within RGG2, four C-terminal arginines (Arg377, Arg383, Arg386 and Arg388) make the most RNA contacts and the most frequent hydrogen bonds in the extended-bound state (Fig. 7C; Figs. S8 and S9C). Their hydrogen-bond partners depend on where the tail binds: bonds to base edges predominate where RGG2 engages the loop, whereas bonds to the phosphate–sugar backbone predominate where it lies along the stem minor groove, the groove RGG2 contacts in 6SNJ (9). RGG2 therefore forms no defined base-recognition site; its chemistry is set by the RNA surface it occupies, consistent with the degenerate specificity of RGG/RG domains (10). In both bound states, RGG2 also remains disordered: it is 94–96% coil (Fig. S10), its conformations overlap with those of the unbound state, and it fluctuates 7–8 times more than the RRM (Fig. S11). A few anchoring arginines on an otherwise mobile tail thus allow RGG2 to bind multivalently to whichever RNA surface is accessible, without adopting a fixed binding mode.

**Figure 7.**
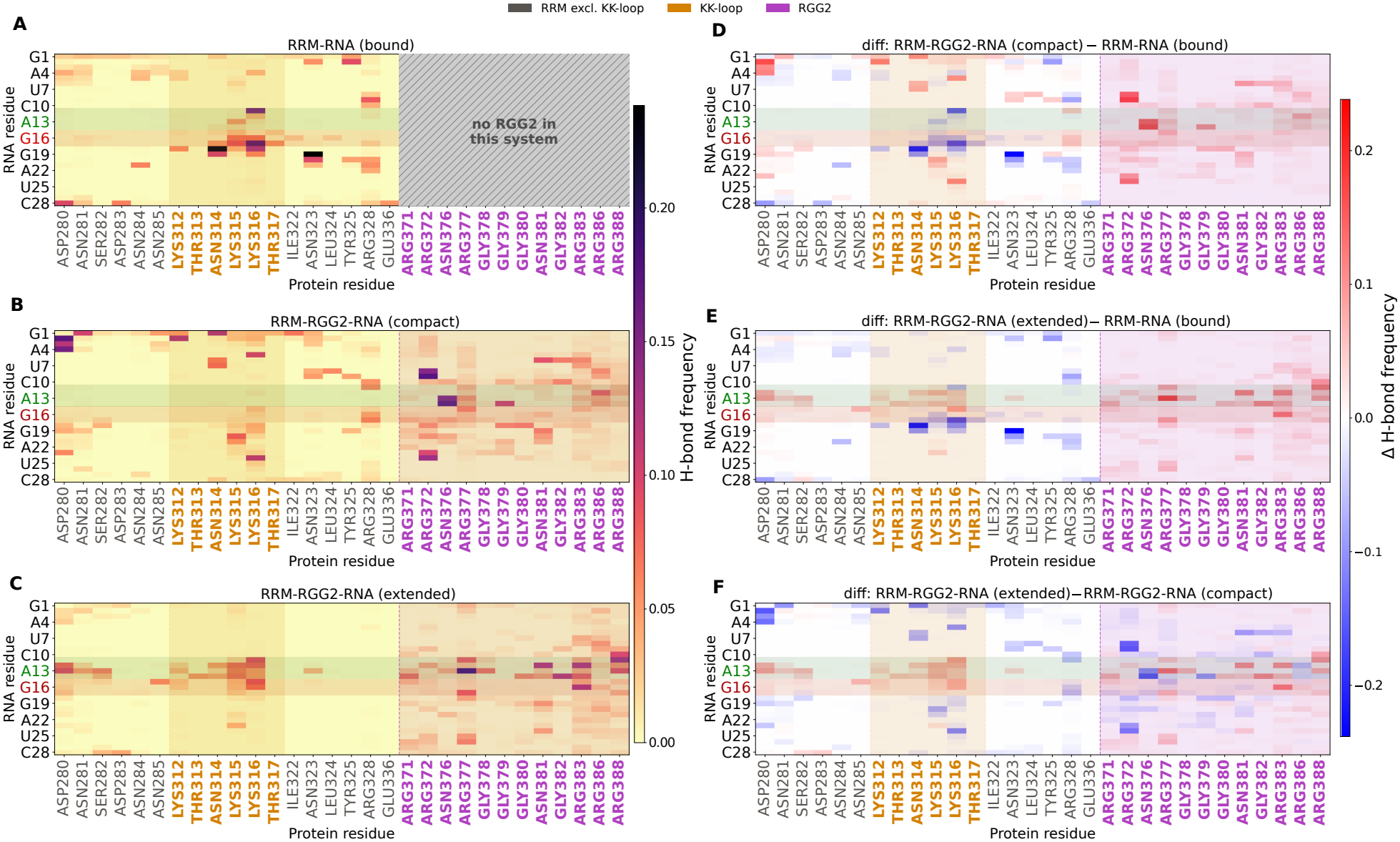
Per-residue protein–RNA pair H-bond frequency. Column 1 (A–C): H-bond frequency — (A) RRM-RNA bound, (B) RRM-RGG2-RNA compact-bound, (C) RRM-RGG2-RNA extended-bound. Column 2 (D–F): H-bond frequence difference between given states (red = stronger in first state). Rows: RNA nucleotides (G1–C28); columns: protein residues. The RGG2 tail (Arg371–Arg388) is highlighted in purple.

### The two halves of the RNA loop are engaged in different bound states

Resolving the interface by RNA region shows that the 5^′^ and 3^′^ halves of the loop are engaged in different bound states (Fig. 6; Fig. S7). Relative to the compact-bound state, the extended-bound state has half the summed contact frequency, yet more contacts with the 5^′^ half (C11–A14), which is the only RNA region to gain contacts: its share of the interface rises from 11% to 38%, and its per-nucleotide contact frequency becomes the highest of any region in any state (Fig. 6L). RGG2 contacts with this segment are unchanged, and the gain comes mainly from the KK-loop, which hydrogen-bonds to it only in the extended-bound state (Fig. 7C,F) and, together with RGG2, holds it from opposite sides in the most populated extended-bound geometry (Fig. 5D). These contacts are carried by A12–A14, which form no strong intramolecular contacts in free SL3 and are barely contacted in the RRM–RNA bound state, but are the most contacted nucleotides of the extended-bound state (Fig. S12). In the extended-bound state, contacts therefore concentrate on the unpaired 5^′^ half of the loop, while those with the stem and the 3^′^ half are at their lowest per nucleotide.

The 3^′^ half, which carries the YNY motif read by the *β*-sheet surface in the NMR structures (8, 9), shows the opposite behavior: it is contacted most in the compact-bound state and least in the extended-bound state, where the RRM core is largely disengaged from it (Fig. 6B,C). In the compact-bound state, contacts of *β*2 and the *β*2–*β*3 loop with the motif are recovered, most fully in the near-native geometry (Figs. 5E and 7B), whereas in the other leading compact-bound geometries RGG2 contacts the motif instead. The two halves of the loop therefore play complementary roles: sequence-specific readout of the YNY motif occurs mainly in the compact-bound ensemble, whereas extended-bound contacts concentrate on the unpaired adenosines of the 5^′^ half, held by RGG2 and the KK-loop.

### RGG2 occupies the open stem terminus of partially folded SL3

At both intermediates (0.5 ≤ *Q*_*RNA*_ ≤ 0.7 and 0.7 ≤ *Q*_*RNA*_ ≤ 0.9), the protein contacts the RNA at the loop and at the stem terminus, but the balance depends on whether RGG2 is present (Fig. S13). Without RGG2, the interaction is weak and largely incidental. Adding RGG2 changes both the extent and the distribution of engagement. With RGG2, the terminus is engaged much more substantially (this ingagment was not observed in at the folded states in the Fig. 5). This complements the RNA-side observations reported previously: The terminus is the least stably paired part of the stem and the last to close (Fig. 3), and it is also where the protein perturbs the RNA at intermediates(fig. S5). The present analysis indicates which element is responsible: where the terminus is transiently single-stranded (or weak non-canonical pairing), it is the RGG2 tail rather than the RRM domain that occupies it — consistent with a degenerate, backbone-directed binder (10) and with FUS crosslinking preferentially to single-stranded regions flanked by sequence of elevated folding propensity (9). We read this as a directional observation rather than a quantitative result.

## DISCUSSION

Our two lines of analysis — the effect of the protein on RNA folding, and the structure of the protein–RNA interface — describe the same complex from opposite sides, and they converge on a consistent picture when read together. Three observations link them directly.

### The protein rigidifies the RNA loop, and the bound geometries show how

At matched extent of RNA folding (Q ¿ 0.9), RRM–RGG2 binding lowers the structural fluctuations of the apical loop below that of the free RNA, graded by engagement (Fig. S5), while leaving the stem duplex untouched. The interface structures identify the physical cause. In the extended-bound state, the dominant configuration sandwiches the RNA loop between RGG2 and the KK-loop from opposite sides, and in all of the four most populated clusters in the compact-bound state, RGG2 contacts the apical loop. An intrinsically flexible loop held by protein elements across a range of bound poses is exactly a loop whose fluctuations are damped. The protein therefore remodels RNA *dynamics*, and it does so through the multivalent, redundant loop contacts resolved in the interface analysis rather than through a single fixed configuration.

### RRM and RGG2 localizes to unpaired nucleotides

The RNA element that RGG2 engages most consistently is unpaired. The apical-loop nucleotides have no base pairing partner, and in the compact-bound state it is RGG2 that contacts them. The folding intermediates show the same preference: the terminal stem, transiently unpaired and passing through non-native registers (Section **??**), is where RGG2 binds too. Across both the loop and the transiently open terminus, RGG2 engages whichever nucleotides lack a pairing partner — consistent with the degenerate, backbone-directed character of RGG/RG domains (10) and with FUS crosslinking preferentially to single-stranded RNA flanked by structured sequence (9). RGG2’s preference for unpaired nucleotides aligns with the finding that arginine–base contacts increase in the unfolded RNA ensemble (46). The folded

RRM, by contrast, engages the RNA more strongly when it is fully folded than when it is not. At the RNA folding intermediates the RRM’s contacts are split between the apical loop and the transiently unpaired terminus and are markedly weaker than those it makes with the folded hairpin. This is the dynamical basis of shape specificity: because the RRM engages productively only once the RNA is correctly folded — and because the protein neither builds nor destabilises that fold – recognition amounts to selection of a pre-formed shape, as inferred from structural and crosslinking data (8, 9).

### RGG2 as a multivalent clamp, and specificity distributed over configurations

Together these analyses define RGG2 as a size- and charge-amplified, multivalent backbone clamp that tightens electrostatically on approach, consistent with the avidity effect described from RGG-repeat titration data — affinity restored not by one strong contact but by many weak, redundant arginine–RNA interactions acting together (10). RGG2 amplifies affinity broadly but not uniformly — additive on the stem and 5^′^ loop, substitutive on the 3^′^ loop, where it assumes contacts the RRM releases. The interface thus grows by avidity, not by acquiring a second sequence-specific site: the RRM remains the sole source of base-specific recognition (8, 9), consistent with its interface lacking the aromatic-stacking residues that anchor canonical sequence recognition (13). The bound geometries show that this division of labor is not a fixed architecture but a distribution over interchangeable configurations. The canonical arrangement – the *β*-sheet surface reading U15–U17, the KK-loop in the major groove, RGG2 along the minor groove of duplex — is the single most populated tight-state geometry, but it accounts for only about a tenth of that state, with the remainder occupied by inverted arrangements in which RGG2 holds the loop and the RRM holds the stem. Specificity and avidity are therefore not merely coupled through a shared surface; which element performs which function varies from configuration to configuration within a single equilibrium ensemble. This is what we interpret as a fuzzy binding interface: not a single complex with a mobile domain, but a set of near-isoenergetic bound geometries that redistribute the same contacts among the same elements. Future work using an unrestrained RRM will be needed to determine how RNA binding reshapes the conformational ensemble of the folded protein domains and whether the contact redistribution observed here persists when RRM flexibility is fully allowed.

## CONCLUSION

Using multithermal–multiumbrella OPES, we resolved the coupled free-energy landscapes of RNA folding and protein–RNA association for the FUS RRM–RGG2:U1 SL3 system, comparing the free RNA, the RRM–RNA complex, and the RRM–RGG2–RNA complex at 310 K. Three findings emerge. RGG2 deepens the bound free-energy well not by adding a second sequence-specific site but through a distributed, non-saturating network of arginine contacts, so that specificity remains with the folded RRM while the tail supplies avidity. This engagement is structurally heterogeneous: rather than one geometry with a mobile tail, the bound state is a distribution over near-isoenergetic poses in which the RRM and RGG2 exchange which part of the RNA each contacts, and the canonical, experimentally-observed arrangement is only the most populated among them. Finally, protein association leaves the native stem-folding equilibrium largely unchanged while reducing the conformational fluctuations of the apical loop.

Together with our earlier finding that RGG2 stabilises the folded RRM, these results describe a disordered tail that exerts an ordering influence on both of its neighbours — the folded domain and the RNA — while itself remaining disordered. This fuzzy, multivalent, unpaired-RNA-directed mode of engagement is the same arginine chemistry implicated in FUS’s RNA-dependent phase separation, suggesting that the interactions characterised here in a single complex underlie FUS’s collective behaviour as well; testing that link, and whether these binding modes shift under disease mutations, are natural next steps.

## DATA AND CODE AVAILABILITY

All input files required to reproduce the simulations, including PLUMED input files, topology files, run parameter (mdp) files, the initial structure (gro) files, and simulation scripts are publicly available on GitHub:https://github.com/gzerze/FUS_RRM_RGG_RNA_input_files.

Computational workflow, analyses, and software are documented in the main text and Supporting Information.

## ACKNOWLEDGEMENTS

GHZ is a Cancer Prevention and Research Institute of Texas (CPRIT) scholar in cancer research and supported by CPRIT-RR220008, the Welch Foundation (Award E-2221 and Catalyst Center for Advanced Bioactive Materials Crystallization Award V-E-0001), and NSF CBET-2442006 (CAREER). The computer simulations presented in this work were performed using the computational resources provided by the Hewlett-Packard Enterprise Data Science Institute at the University of Houston.

