## Supporting Information for "The intrinsically disordered RGG2 region reorganizes the RNA-binding interface of the FUS RNA recognition motif"

E-mail: gzerze@uh.edu

### Supporting Text

#### Sampling Method

On-the-fly Probability Enhanced Sampling (OPES) was employed for enhanced sampling. This technique involves the introduction of a bias potential to sample from a modified target probability distribution, as outlined by Invernizzi et al.[1] The target probability distribution is strategically designed to eliminate bottlenecks in the canonical Boltzmann distribution. Although OPES primarily operates as a collective variable-based technique, it possesses the versatility to sample generalized ensembles, such as the multicanonical or multithermal–multiumbrella ensembles.[2] This is achieved by using the potential energy (and/or volume) together with a system-specific collective variable(CV) as biased quantities, with appropriately constructed target distributions.[2,3] In this work, the multithermal component expanded the ensemble over 300 -480 K using the potential energy, while the multiumbrella component biased the native-contact fraction $Q_{\mathrm{RNA}}$(eq. S1) and the protein–RNA COM distance (main text).

#### Order Parameter

The order parameter $Q$ is defined by the following expression:

$$\mathrm{Q} = \frac{1}{N} \sum_{i,j} \frac{1}{1 + \exp(\gamma(r_{ij} - \lambda r_{ij}^{0}))}, \tag{S1}$$

following the generalized definition of $Q$ used in previous work,[4,5] in which the summation runs over the $N$ atom pairs $(i, j)$ deemed to be in contact in the reference structure. Two separate $Q$ order parameters are used (Table 1): $Q_{\mathrm{RNA}}$, defined over the native contacts of the RNA stem and biased to drive folding, and $Q_{\mathrm{RRM}}$, defined over the native contacts of the RRM and restrained to maintain the folded RRM. Contact lists are built from all heavy(non-hydrogen) atom pairs within a cutoff distance in the reference structure, taken here as 0.5 nm. In Eq. S1, $r_{ij}^0$ and $r_{ij}$ are the distances between atoms $i$ and $j$ in the reference and instantaneous configurations, respectively; the smoothing parameter $\gamma$ is set to 50 $nm^{-1}$ and $\lambda$ to 1.5.[5]

#### Equilibration

Following an energy minimization step, systems were equilibrated using the following strategy. First, an equilibration was conducted in the NVT ensemble for 100 ps with a time step of 2 fs using a velocity rescaling thermostat[6] to keep the temperature at 300 K. Then, a 100 ps equilibration in the NPT ensemble was conducted with a 2 fs time step, using a Parrinello–Rahman barostat[7,8] to maintain the pressure at 1 bar and a velocity-rescaling thermostat[6] o keep the temperature at 300 K. This brief equilibration is followed by a 1 ns NPT equilibration at 390 K and P = 1 bar prior to starting MM-OPES simulations. This step should not be skipped for appropriate biasing of potential energy. During production runs, the temperature was maintained constant at any given run temperature using a velocity-rescaling thermostat[6](1 ps time constant) and the pressure at 1 bar with an isotropic Parrinello–Rahman barostat[7,8] (2 ps time constant). Electrostatic interactions were calculated using the particle-mesh Ewald method[9] with a real space cutoff distance of 1 nm. A cutoff distance of 1 nm was also used for the van der Waals interactions. Production simulations are performed with the same parameters as the last equilibration step.

#### Free Energy Surface Calculation

The unbiased free-energy surface (FES) projected on two collective variables ($CV_1$,$CV_2$), at temperature $T'$ is giving by the formula,

$$F(CV_1, CV_2) = -\frac{1}{\beta'} \log P_{\beta'}(CV_1, CV_2), \tag{S2}$$

where $P_{\beta'}(CV_1, CV_2)$ is the unbiased probability of observing a microstate with a given value of $CV_1$ and $CV_2$ at a given inverse temperature $T' = 1/(k_B\beta') = 310$ K. In other words, $P_{\beta'}(CV_1, CV_2)$ is calculated as the weighted histogram of given $CV_1$ and $CV_2$ with the weights $w(\mathbf{R})$ described as

$$w(\mathbf{R}) = e^{(\beta_0-\beta')(U+PV)+\beta_0 v(U,CV_1',CV_2')} \tag{S3}$$

where $CV_1'$ and $CV_2'$ are the CVs that are used for biasing the given simulations (which may or may not be the same as $CV_1$ and $CV_2$), $v$ is the bias potential,[2,10] and $\beta_0$ is the inverse running temperature $T_0 = 1/(k_B\beta_0)(=390$ K).

$O(\mathbf{R})$ is the ensemble average of any observable, and can be calculated at any inverse temperature, $\beta'$, of interest by using the partial weights of the microstates:

$$\langle O(\mathbf{R})\rangle_{\beta'} = \frac{\langle O(\mathbf{R})w(\mathbf{R})\rangle_{\beta_0,v}}{\langle w(\mathbf{R})\rangle_{\beta_0,v}} \tag{S4}$$

where $\langle\cdot\rangle_{\beta'}$ is the average over the unbiased (isothermal-isobaric) ensemble at the temperature, $T'$, of interest, $w(\mathbf{R})$ is given by Eq. 3, and $\langle\cdot\rangle_{\beta_0,v}$ are the averages over the biased ensemble at the running temperature $T_0$ with bias potential $v$.

Three of the surfaces reported here use the protein–RNA center-of-mass distance $d_{COM}$ (or $r$) as a collective variable–either alone, as the one-dimensional PMF $F(d_{COM})$, or jointly with $CV_1 = Q_{\mathrm{RNA}}$ as the two-dimensional surface $F(CV_1, d_{COM})$. Because $d$ is the magnitude of a vector in three-dimensional space, the number of configurations (solid-angle orientations) consistent with a given $d_{COM}$ grows with the spherical-shell volume $4\pi d_{COM}^2\,\mathrm{d}d_{COM}$. The weighted-histogram densities entering either surface therefore carry, even in the absence of any genuine protein–RNA interaction, an intrinsic geometric factor

$$P_{\beta'}(\cdot, d_{COM}) \propto d_{COM}^2\, P_{\beta'}^{\mathrm{int}}(\cdot, d_{COM}), \tag{S5}$$

where $(\cdot)$ denotes the (possibly empty) set of remaining collective variables and $P_{\beta'}^{\mathrm{int}}$ is the interaction-only density with the shell-volume factor removed. Inserting the raw density into Eq. (S2) thus introduces a purely entropic, geometry-induced contribution $-\frac{2}{\beta'} \log d_{COM}$, unrelated to the protein–RNA interaction, into any surface that includes $d_{COM}$. We remove it by defining the Jacobian- (shell-volume-) corrected free-energy surface

$$F_J(\cdot, d_{COM}) \;=\; F(\cdot, d_{COM}) \;+\; \frac{2}{\beta'} \log d_{COM} \;=\; -\frac{1}{\beta'} \log\left[\frac{P_{\beta'}(\cdot, d_{COM})}{d_{COM}^2}\right], \tag{S6}$$

which reduces to $F_J(d_{COM}) = F(d_{COM}) + \frac{2}{\beta'} \log d_{COM}$ for the one-dimensional marginal ($(\cdot) = \varnothing$) and to $F_J(CV_1, d_{COM}) = F(CV_1, d_{COM}) + \frac{2}{\beta'} \log d_{COM}$ for the joint surface ($CV_1 = Q_{\mathrm{RNA}}$), with $F(\cdot, d_{COM})$ and $P_{\beta'}(\cdot, d_{COM})$ given by Eqs. (S2)–(S3) in each case.

$F_J$ is referenced consistently across panels E–G of Fig. 2. Panel E is re-zeroed at the fully dissociated end of the sampled range, $\Delta G_J(d_{COM}) = F_J(d_{COM}) - F_J(d_{\mathrm{ref}})$ with $d_{\mathrm{ref}} = 5$ nm, giving the reported binding free energy $\Delta G_b = \min_{d_{COM} \in \mathcal{S}} \Delta G_J(d_{COM})$; panels F and G are instead re-referenced to their own global minimum, $F_J(\cdot, d_{COM}) \leftarrow F_J(\cdot, d_{COM}) - \min_{(\cdot, d_{COM}) \in \mathcal{S}} F_J(\cdot, d_{COM})$.

We also calculated the effective sample size (ESS) at different temperatures to assess the statistical significance of the reweighted FES at 310 K as follows:[2,10,11]

$$n_{\mathrm{eff}}(\beta') = \frac{(\sum_i w_i)^2}{\sum_i w_i^2} \tag{S7}$$

where $w_i = e^{(\beta_0 - \beta')(U_i + PV_i) + \beta_0 v(U_i, CV'_{1i}, CV'_{2i})}$ are the importance sampling weights of the $i$-th configuration of the trajectory, and $U_i$, $V_i$, $CV'_{1i}$, and $CV'_{2i}$ are the potential energy, volume, $Q_{RNA}$ and $d_{COM}$ for the same configuration.

### Supporting Tables

Table S1: Weighted canonical Watson-Crick base-pair probability across the four Q-window basins, ordered from the stem terminus (G1:C28) inward. Computed with barnaba[12] `annotate()` (strict `"WCc"` classification).

| Pair ($5'$:$3'$) | q-0-0.2 | q-0.5-0.7 | q-0.7-0.9 | q-0.9-1 |
| --- | --- | --- | --- | --- |
| G1:C28 | 0.000 | 0.002 | 0.054 | 0.779 |
| G2:C27 | 0.000 | 0.006 | 0.308 | 0.897 |
| G3:C26 | 0.000 | 0.007 | 0.336 | 0.840 |
| A4:U25 | 0.000 | 0.015 | 0.307 | 0.763 |
| U5:A23 | 0.000 | 0.366 | 0.735 | 0.805 |
| U6:A22 | 0.000 | 0.797 | 0.825 | 0.864 |
| U7:A21 | 0.001 | 0.864 | 0.865 | 0.860 |
| C8:G20 | 0.000 | 0.885 | 0.865 | 0.862 |
| C9:G19 | 0.043 | 0.920 | 0.904 | 0.906 |
| C10:G18 | 0.106 | 0.879 | 0.832 | 0.883 |

Table S2: Base-pair contact frequency (barnaba `annotate`, any classified interaction type – WC, Hoogsteen, sugar-edge, any cis/trans – not restricted to canonical WC) at the $5'$ terminal stem positions (G1–A4) across the four Q-window basins.

| Pair | Register | q-0-0.2 | q-0.5-0.7 | q-0.7-0.9 | q-0.9-1 |
| --- | --- | --- | --- | --- | --- |
| G1:C28 | native | 0.000 | 0.008 | 0.084 | 0.921 |
| G1:C27 | shift −1 | 0.003 | 0.168 | 0.536 | 0.005 |
| G1:C26 | shift −2 | 0.084 | 0.655 | 0.004 | 0.000 |
| G2:C27 | native | 0.001 | 0.013 | 0.387 | 1.000 |
| G2:C26 | shift −1 | 0.001 | 0.178 | 0.539 | 0.002 |
| G2:U25 | shift −2 | 0.084 | 0.683 | 0.006 | 0.000 |
| G3:C26 | native | 0.000 | 0.019 | 0.448 | 0.999 |
| G3:U25 | shift −1 | 0.002 | 0.162 | 0.486 | 0.009 |
| G3:C24 | shift −2 | 0.083 | 0.722 | 0.031 | 0.000 |
| A4:U25 | | 0.000 | 0.047 | 0.486 | 0.988 |
| A4:C24 | shift −1 | 0.005 | 0.340 | 0.505 | 0.185 |

Table S3: Canonical Watson-Crick base-pair probability of the RRM-RNA and RRM-RGG-RNA simulations across the two intermediates, ordered from the stem terminus (G1:C28) inward. Computed with barnaba[12] `annotate()` (strict `"WCc"` classification).

| | intermediate 1 (q-0.5-0.7) | | intermediate 2 (q-0.7-0.9) | |
|---|---|---|---|---|
| Pair ($5'$:$3'$) | RRM-RNA | RRM-RGG-RNA | RRM-RNA | RRM-RGG-RNA |
| G1:C28 | 0.190 | 0.000 | 0.178 | 0.091 |
| G2:C27 | 0.213 | 0.047 | 0.456 | 0.457 |
| G3:C26 | 0.212 | 0.047 | 0.497 | 0.512 |
| A4:U25 | 0.205 | 0.028 | 0.422 | 0.444 |
| U5:A23 | 0.432 | 0.663 | 0.623 | 0.644 |
| U6:A22 | 0.693 | 0.855 | 0.699 | 0.786 |
| U7:A21 | 0.645 | 0.843 | 0.811 | 0.849 |
| C8:G20 | 0.655 | 0.914 | 0.831 | 0.882 |
| C9:G19 | 0.674 | 0.957 | 0.792 | 0.900 |
| C10:G18 | 0.669 | 0.928 | 0.796 | 0.918 |

### Supporting Figures

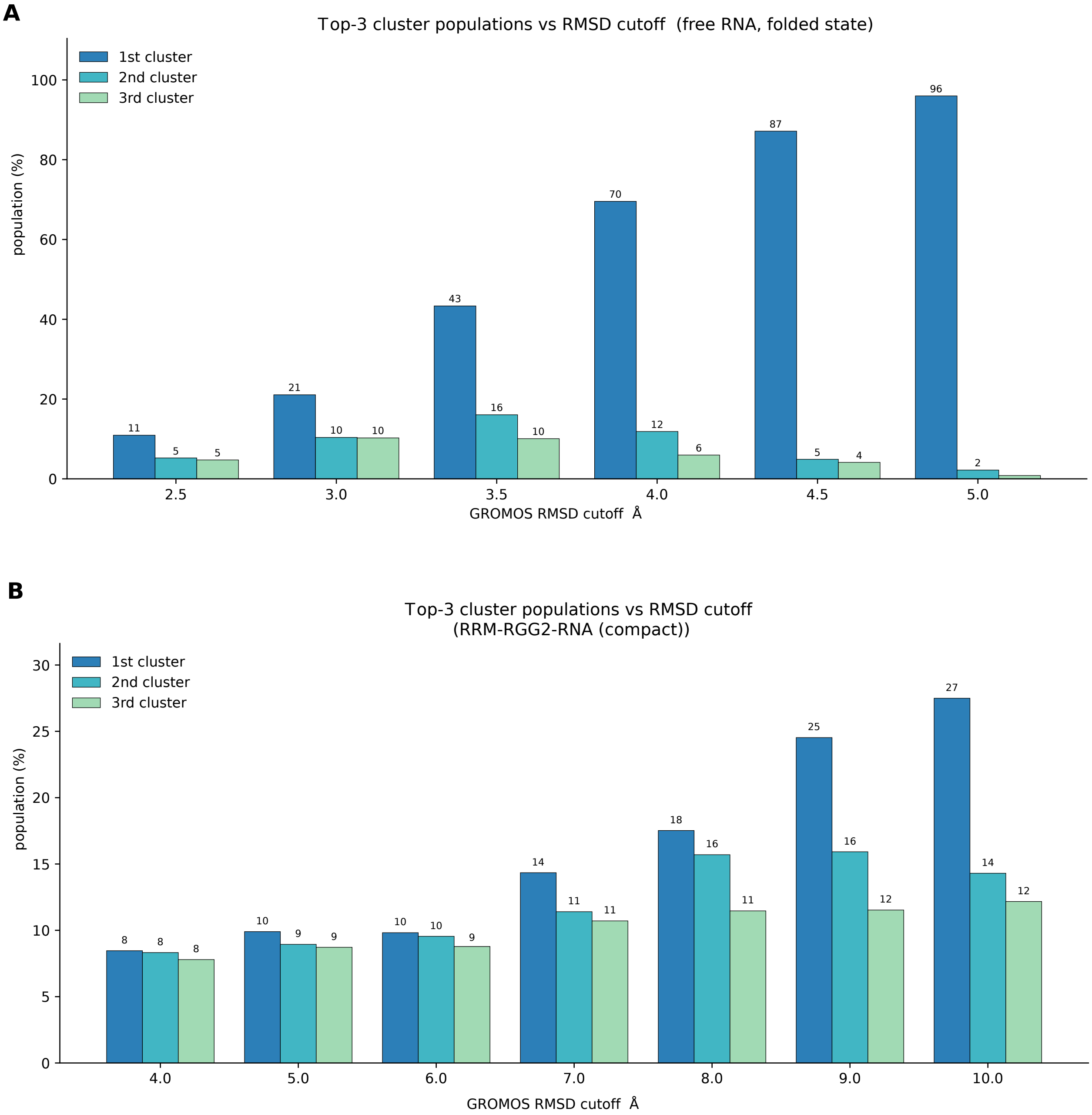


Figure S1: **Population of the three most populated structural clusters as a function of the GROMOS clustering cutoff.** Clusters were assigned with the GROMOS algorithm,[13] which groups conformations by mutual RMSD below a chosen cutoff. **(A)** Folded free RNA ($Q_{RNA} \geq 0.9$). **(B)** RRM–RGG2–RNA tight state($Q_{RNA} \geq 0.9$, and $2.5 \geq d_{COM} \geq 1.5$), clustered on the RRM and RNA with the RGG2 tail excluded; state definitions follow the main text (Fig. 2). The free RNA converges onto a single dominant cluster as the cutoff is relaxed (rank-1 reaching 96% at 5 Å), whereas the tight-state ensemble remains distributed across several near-equally populated clusters at all cutoffs, confirming that its structural heterogeneity is intrinsic and not an artefact of the clustering threshold.

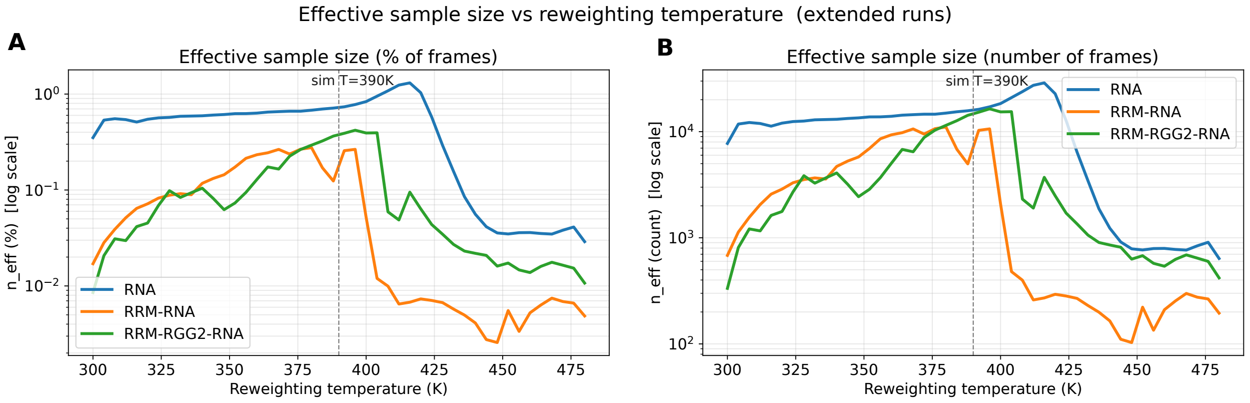


Figure S2: **Effective sample size (ESS) as a function of reweighting temperature.** ESS (Eq. S7) quantifies how many statistically independent samples remain after reweighting the biased ensemble from the run temperature to a given target temperature. **(A)** ESS as a percentage of the total number of frames. **(B)** ESS as an absolute number of effective frames.

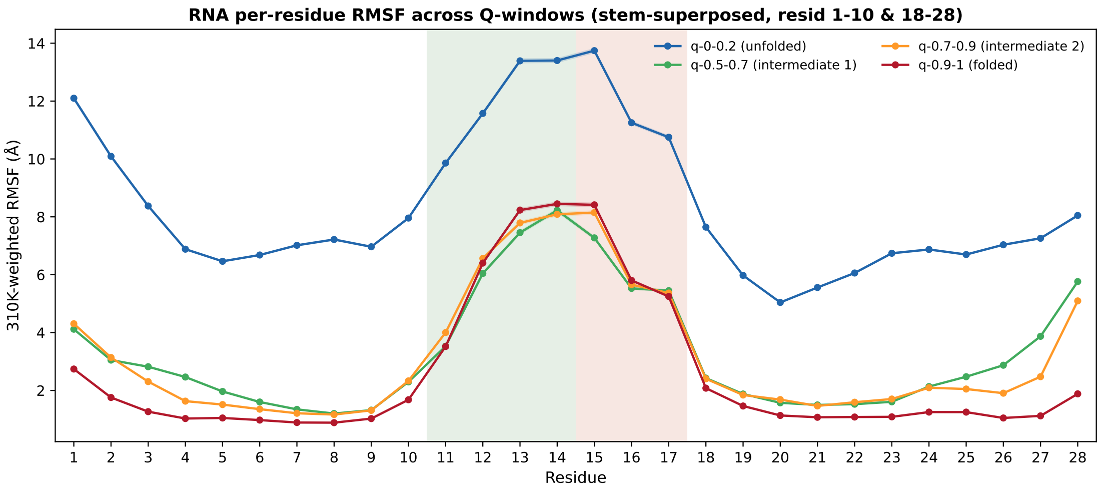


Figure S3: **Per-residue RNA RMSF across the folding (Q-window) trajectory.** Root-mean-square fluctuation (RMSF, Å) of each RNA residue's heavy atoms, computed independently for the four native-contact-fraction (Q) windows sampled for the isolated RNA (unfolded, q = 0–0.2; two intermediates, q = 0.5–0.7 and q = 0.7–0.9; folded, q = 0.9–1). For each window, all frames were iteratively Kabsch-superposed onto the population-mean structure of the 10-bp stem (residues 1–10 and 18–28) so that fluctuations reflect internal RNA flexibility rather than global tumbling. Shaded band marks the C11–U17 apical loop. In the three higher-Q windows, RMSF collapses onto a common low-fluctuation stem (∼1–4 Å) with a shared maximum at the loop tip (residues 14–15, ∼7.7–8.7 Å); the fully unfolded window instead shows elevated RMSF across the entire stem, not just the loop.

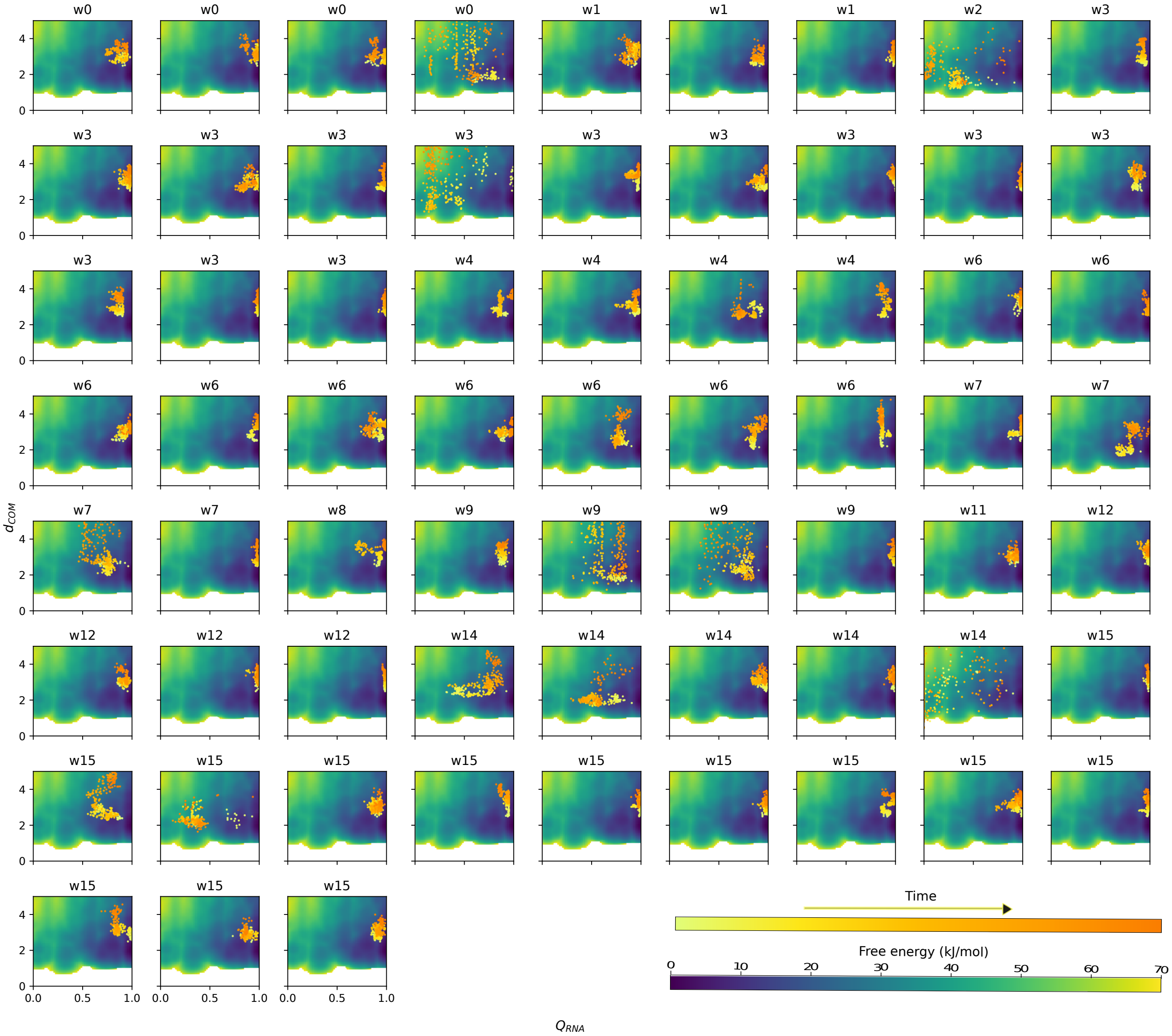


Figure S4: Each of the 66 panels shows one individual tight → unbound transition path (last exit from the compact-bound state, first entry into the unbound state) for the RRM–RGG2–RNA system, plotted in $(Q_{\mathrm{RNA}}, d_{\mathrm{COM}})$ space and labeled by the walker (w0–w15) it came from. The background heatmap is the reweighted, shell-volume-corrected free energy surface $F(Q, d)$ at 310 K (viridis colormap, 0–70 kJ/mol). Scatter points trace the actual trajectory of each transition (Wistia colormap, pale yellow → orange along the unscaled bar), showing its progression in time from the compact-bound state (pale yellow) to the unbound state (orange). In 56 of 66 panels, paths pass through the extended-bound state ($2.5 < d \leq 4.0$ nm) en route from compact-bound to unbound, making the extended-bound state a common intermediate.

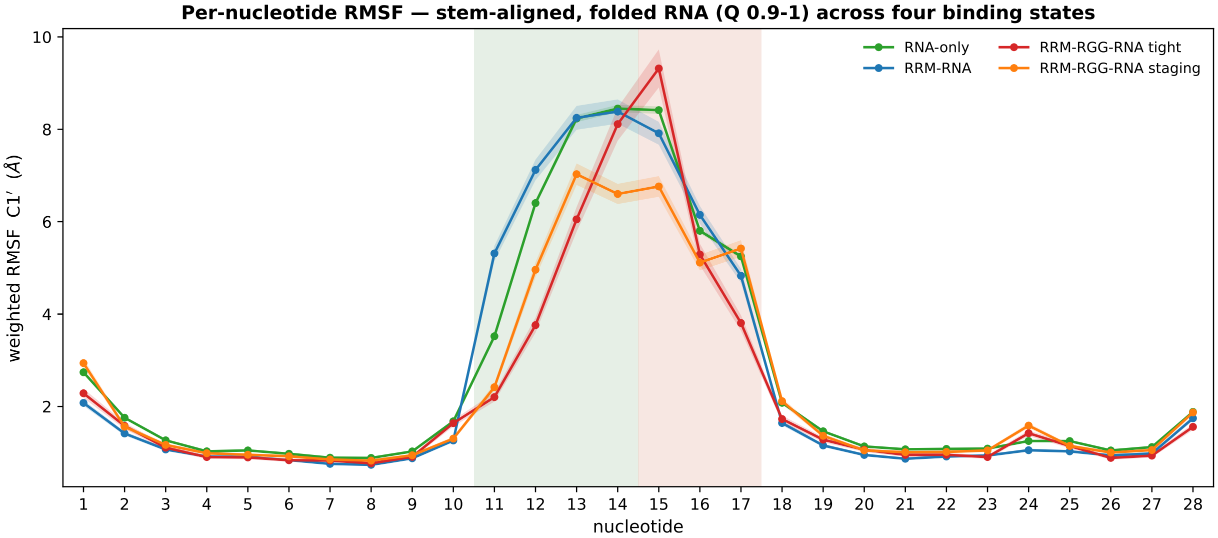


Figure S5: **Per-residue RNA RMSF across the folded states(Q-0.9-1) of three simulations.**. Stem-aligned, per-nucleotide C1$'$ RMSF of the folded ($Q$ 0.9–1) RNA hairpin, compared across four states: free RNA-only, RRM-RNA bound, RRM-RGG-RNA extended-bound ($d$ = 2.5–4 nm), and RRM-RGG-RNA compact-bound ($d$ = 1.5–2.5 nm). The C11–U17 loop is highlighted (green/red). The rigid double-helical stem (residues 1–10, 18–28) shows uniformly low RMSF ($\sim$1–1.3 Å) in every state, indicating the protein does not alter the stem's intrinsic flexibility. The loop, in contrast, is differentially affected: RRM-RNA binding leaves loop RMSF unchanged relative to free RNA, while RRM-RGG-RNA binding changes loop RMSF.

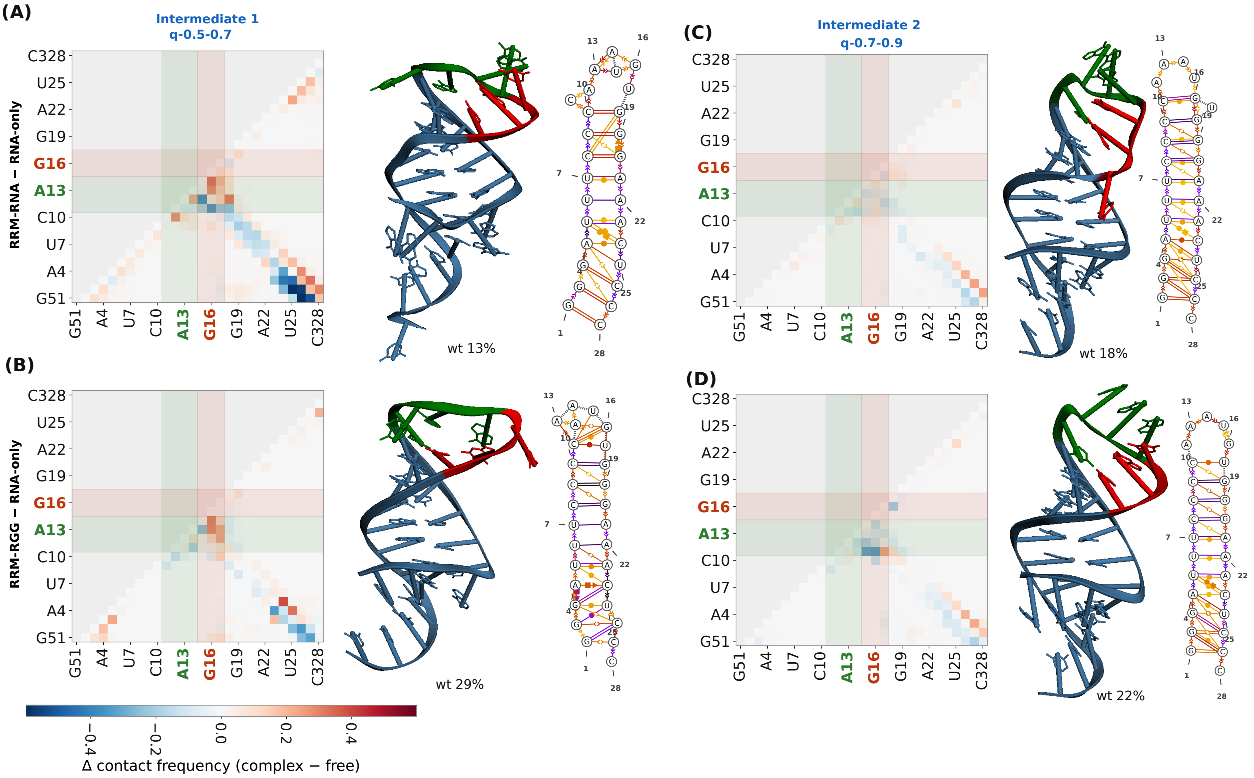



Figure S6: RRM-RNA drives premature, out-of-order closure of the stem terminus during folding, while RRM-RGG-RNA keeps it open longer. (A, B) Whole-basin, RNA–RNA contact-frequency differences (bound − free RNA-only) for RRM-RNA and RRM-RGG-RNA at intermediate 1 ($Q$ 0.5–0.7); (C, D) same at intermediate 2 ($Q$ 0.7–0.9). The terminal region (G1:C28–A4:U25, bottom-right/top-left corner of each map) shows a clear asymmetry at intermediate 1. (B), matching the base-pair probabilities in Table S3 (0.19–0.21 for RRM-RNA vs. 0.00–0.05 for RRM-RGG-RNA) – terminal closure ahead of the rest of the stem, which is still largely unformed at this Q-window (inner-stem pairs U5:A23–C10:G18 only 0.43–0.69 for RRM-RNA). By intermediate 2 (C, D) this asymmetry largely resolves, with terminal pairing converging between the two systems (0.18–0.50 vs. 0.09–0.51). Each panel's 3D structure is the rank-1 cluster medoid and 2D diagram a top-3-pooled resample (rank-1/top-3 population: RRM-RNA 13.3%/24.8% and 18.6%/37.8%; RRM-RGG-RNA 29.2%/60.6% and 22.2%/57.8%, intermediate 1/2 respectively) and are illustrative only; the whole-basin contact maps (A–D, left) and Table S3 remain the quantitatively reliable source for the terminus result.

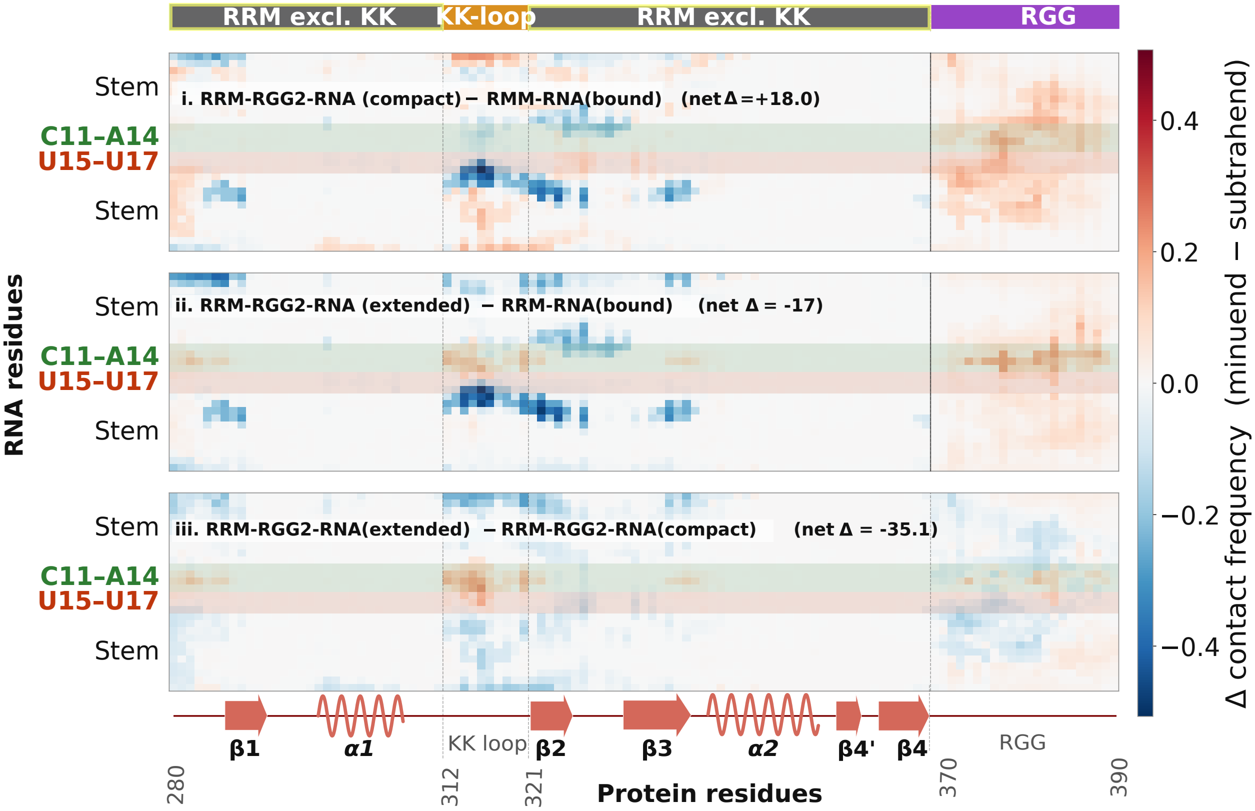


Figure S7: Pairwise contact difference maps on a shared diverging scale (red = stronger in the first/minuend basin, blue = stronger in the second/subtrahend basin). **(i)** RRM–RGG2 compact-bound − RRM bound (net $\Delta = +18$). **(ii)** RRM–RGG2 extended-bound − RRM bound (net $\Delta = -17.1$). **(iii)** RRM–RGG2 extended-bound − RRM-RGG2 compact-bound (net $\Delta = -35.1$).

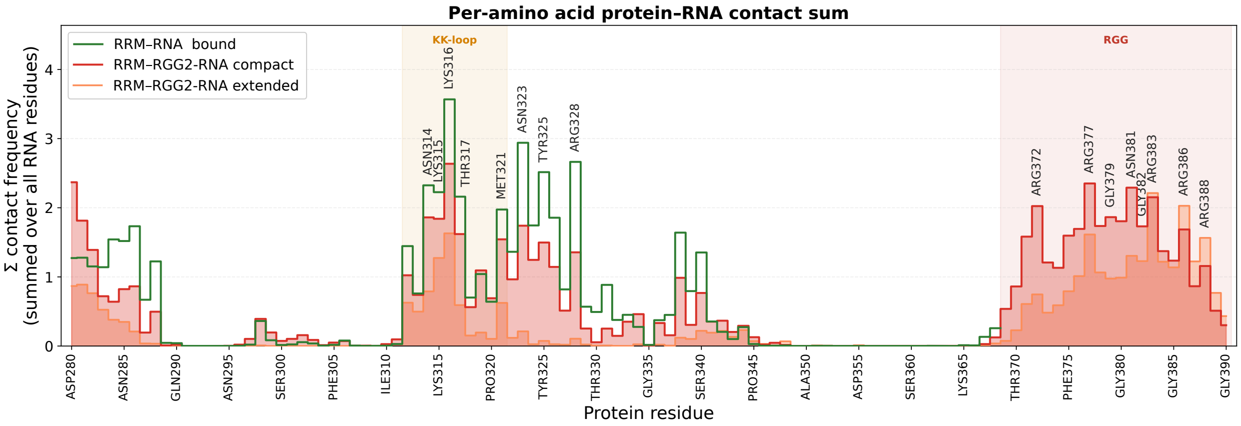


Figure S8: **Per-residue protein–RNA contact sum identifies the multivalent RGG2 arginine network (8 Å cutoff).** Contact-frequency map (summed per protein residue) for the RRM–RNA bound state (green; RRM, res 280–369), the RRM–RGG2-RNA compact-bound state (red), and the extended-bound state (orange). Shaded: KK-loop (312–321), RGG tail (370–390); strongest residues labeled. In the compact-bound state a distributed set of RGG arginines (Arg 371, Arg377, Arg383, Arg386, Arg388) dominates the added interface. In the extended-bound state, Arg377, Arg383, Arg386, Arg38 become dominant in number of contact with RNA.

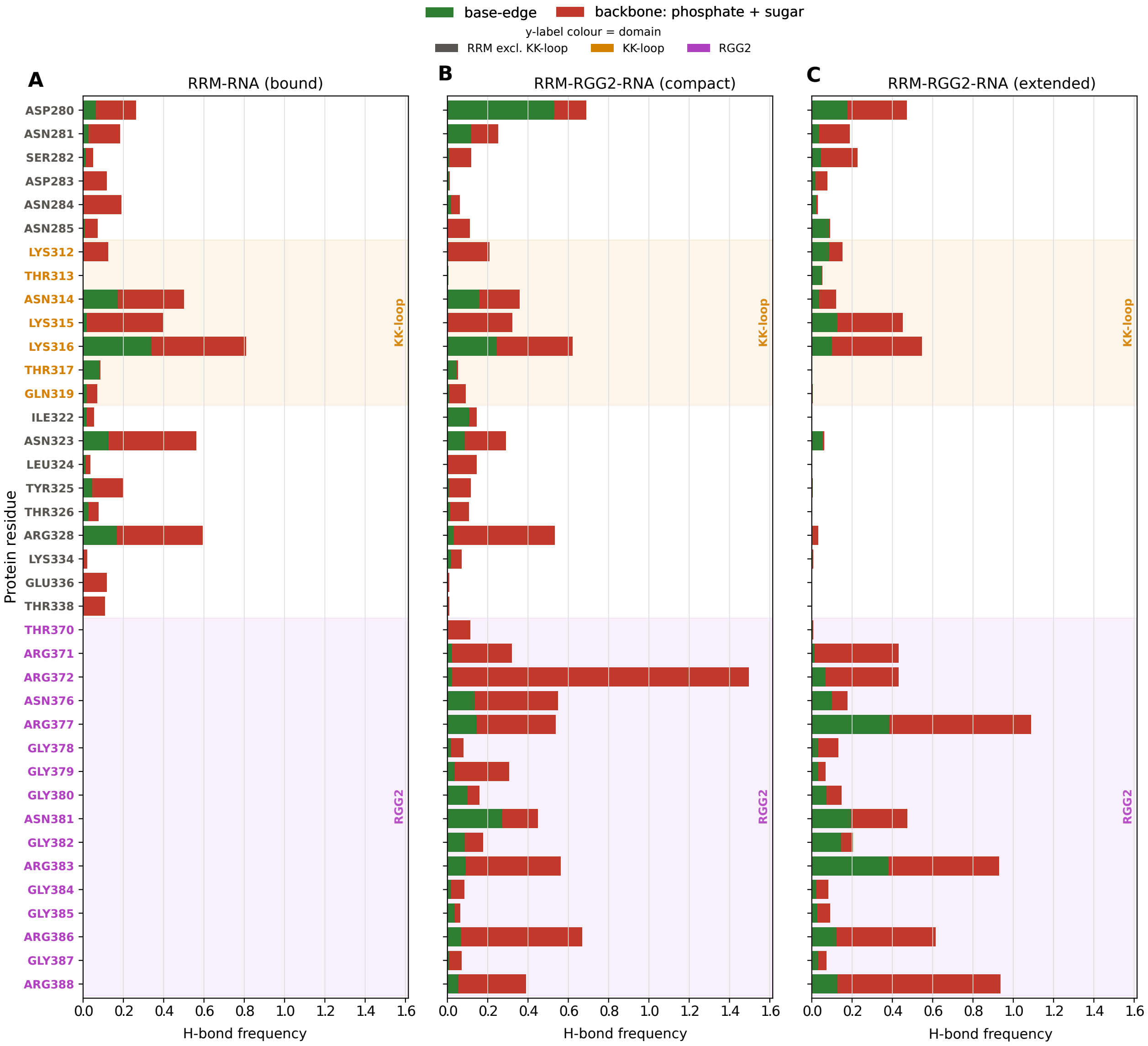


Figure S9: **Protein–RNA hydrogen bonds classified as base-edge versus backbone.** Per-residue H-bond frequency (summed over all RNA nucleotides), split by RNA acceptor into base-edge (ring N, carbonyl O; green) and phosphate/sugar backbone (phosphate + sugar O; red), for **(A)** RRM–RNA bound, **(B)** RRM–RGG2–RNA compact-bound, and **(C)** RRM–RGG2–RNA extended-bound. Residue labels are coloured by domain: RRM excl. KK-loop (grey), KK-loop (orange), RGG2 (purple). H-bonds are counted with a donor–acceptor distance $< 3.5$ Å and a donor–H$\cdots$acceptor angle $> 120^\circ$.

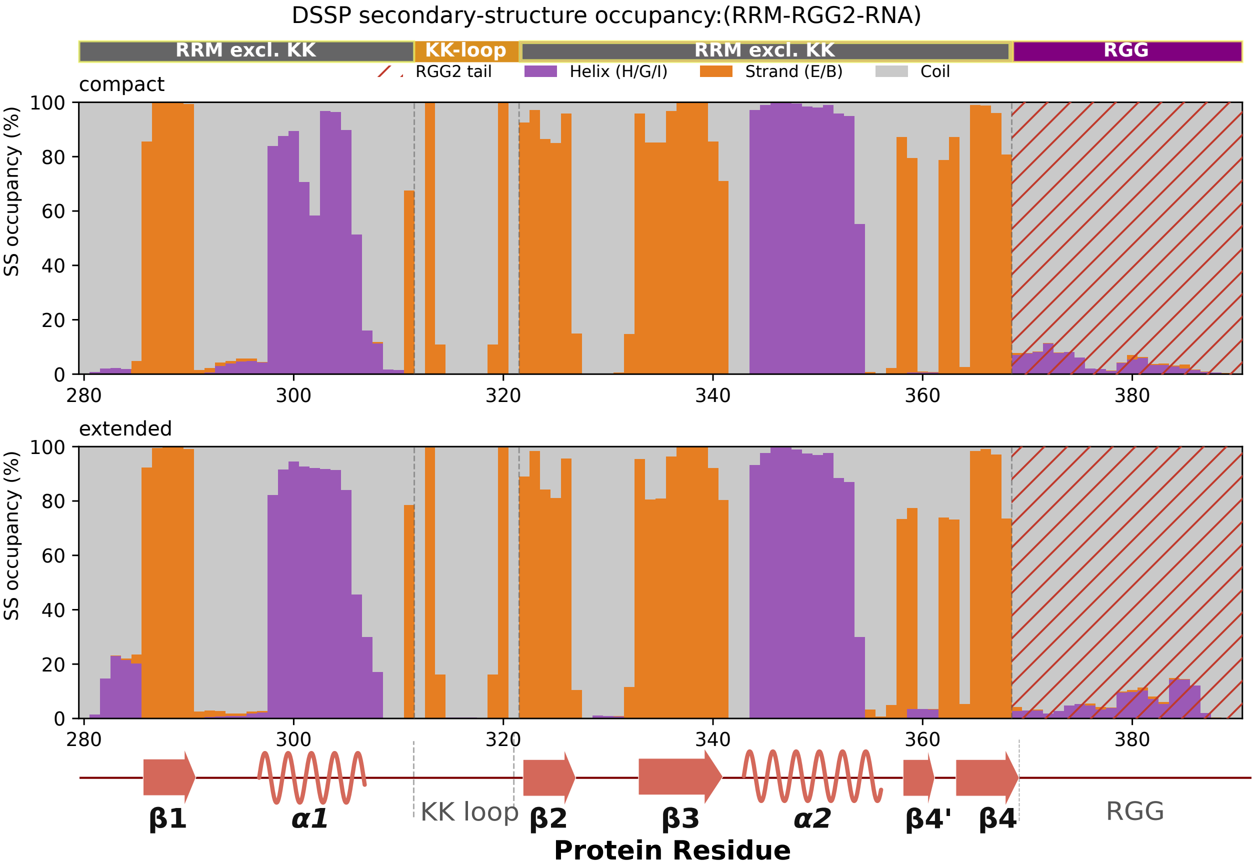



Figure S10: **The RGG2 tail remains predominantly coil-like in both bound states and does not acquire stable secondary structure (SS) upon RNA binding.** per-residue secondary-structure occupancy (mdtraj Kabsch–Sander DSSP, simplified three-state scheme: helix H/G/I, strand E/B, coil) for the RRM–RGG2 protein in the (**top**) compact-bound and (**bottom**) extended-bound states of the RRM–RGG–RNA simulation. Domain bars above each panel mark the RRM core excluding the KK-loop (blue), the KK-loop (orange, residues 312–321), and RGG2 (red/hatched, residues 370–390); the schematic below indicates the canonical RRM topology. RGG2, by contrast, is coil-dominated throughout (94–96% coil on average) in both states. Helical occupancy in the proximal tail (residues ∼370–385) remains below ∼15% in every residue and in both states, indicating that helical conformations are transiently sampled but never stably populated.

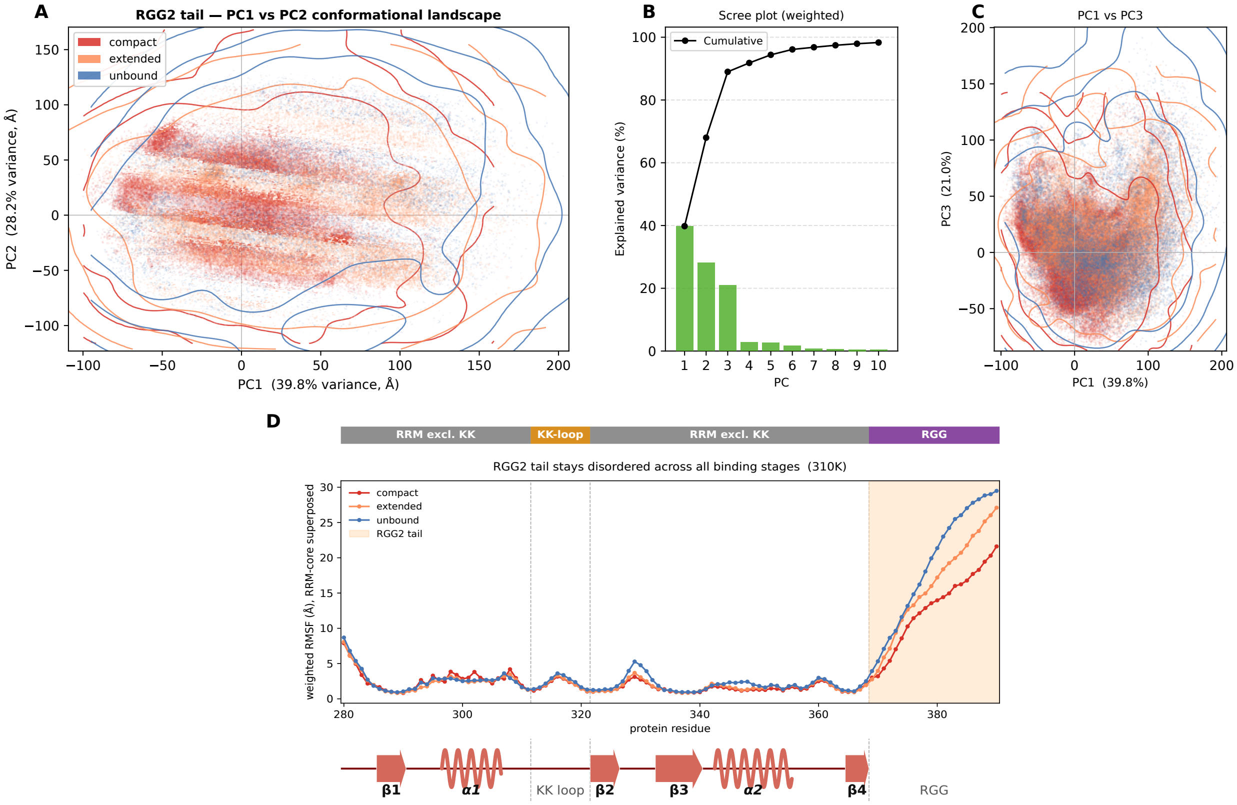


Figure S11: **The RGG2 tail remains dynamic across all binding stages.** Essential-dynamics analysis of the RGG2 tail (res 370–390) in RRM–RGG2–RNA, pooled across three protein–RNA distance states — compact-bound (red), extended-bound (orange), and unbound (blue) — after rigid-body Kabsch superposition on the RRM (res 280–369). **(A)** PC1–PC2 landscape: The three states overlap in one continuous cloud with no discrete sub-states — the tail is not partitioned into distinct bound and unbound conformers. **(B)** Scree plot of the weighted covariance: PC1–PC3 capture $\sim$87 % of the variance, consistent with diffuse, low-dimensional flexibility rather than a few well-defined modes. **(C)** PC1–PC3 projection, again showing full basin overlap. **(D)** Per-residue RMSF after RRM superposition (shaded: RGG2 tail, res 370–390). The folded core stays rigid ($\sim$0.2 nm) in all basins while the tail fluctuates $\sim$7–8$\times$ more (mean tail RMSF 1.39/1.57/1.61 nm for compact-bound/extended-bound/unbound), with only a mild stiffening toward the bound state.

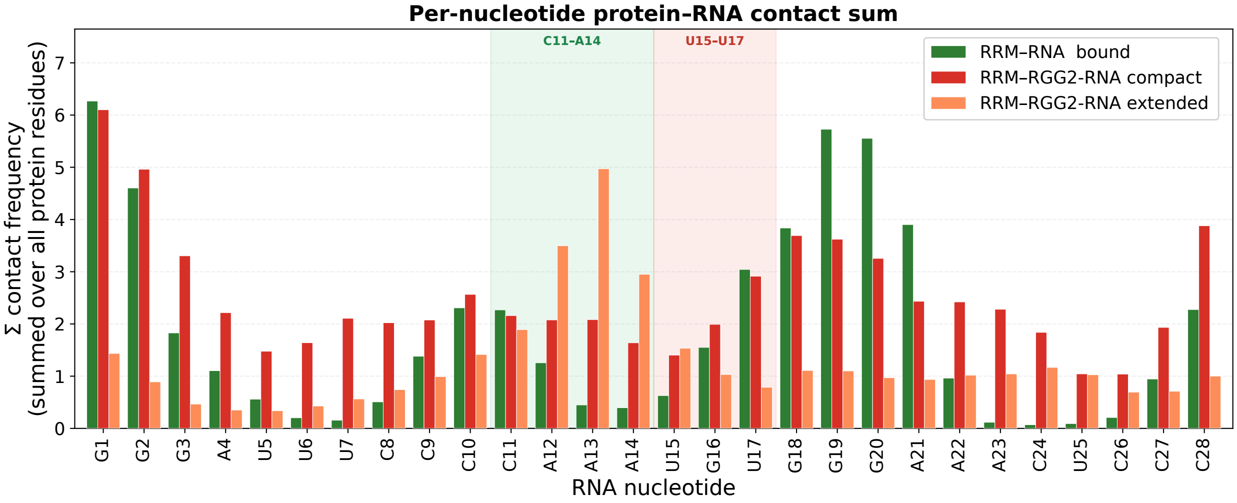


Figure S12: **Per-nucleotide protein–RNA contact sum (8 Å cutoff).** Contact-frequency map (summed per RNA nucleotide) for the RRM–RNA bound state (green), the RRM–RGG2–RNA compact-bound state (red), and the RRM–RGG2–RNA extended-bound state (orange). Shaded: the $5'$ loop half C11–A14 (green) and $3'$ half U15–U17 (red); G1 and C28 are the terminal-cap residues.

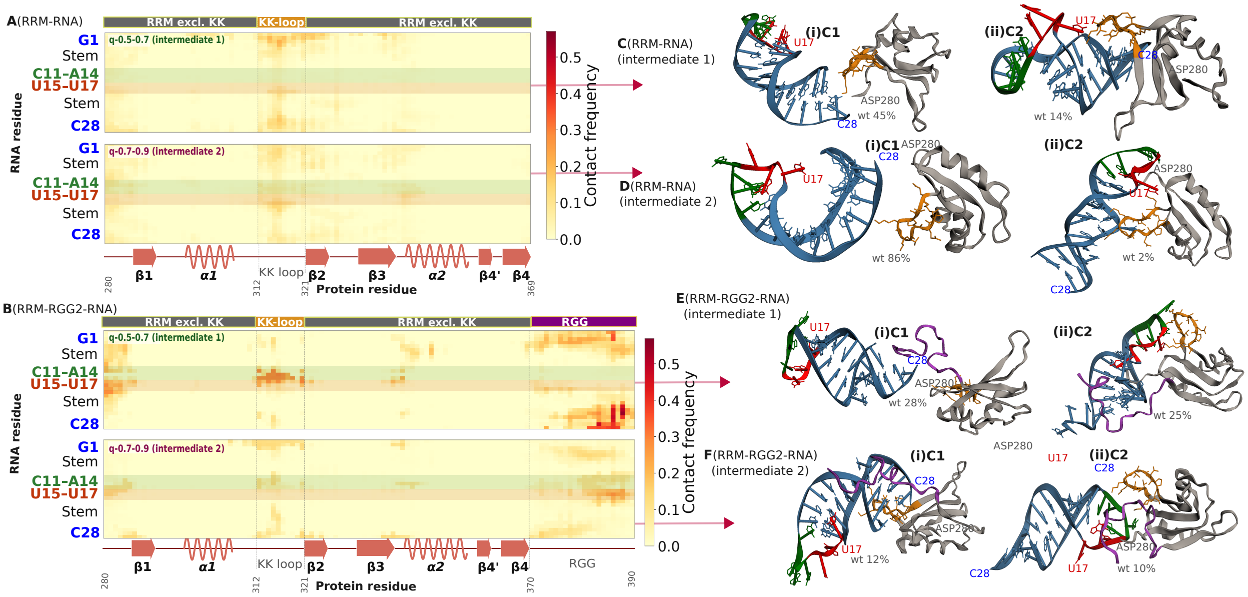


Figure S13: **Protein–RNA contact patterns of partially folded RNA together with representative structures.** (**A**) protein–RNA heavy-atom contact frequency (8 Å cutoff) for RRM-RNA at intermediate 1 ($Q_{\mathrm{RNA}}$ 0.5–0.7) and intermediate 2 ($Q_{\mathrm{RNA}}$ 0.7–0.9). (**B**) Same analysis for RRM-RGG-RNA at intermediate 1 and intermediate 2. (**C**) Representative RRM-RNA structures at intermediate 1: (i) c1, the dominant cluster ( 45.5% population), showing a minimal, glancing contact – RRM N-terminus (residue 280) and KK-loop (315–316) touching only the RNA stem termini (nucleotides 1, 27, 28) (ii) c2 ( 14.3%), a broader pose in which RRM N-terminus (280–285) and KK-loop (312–323) contact both the terminal stem (1–4, 19, 27, 28) and the edge of the loop (nucleotide 17). (**D**) Representative RRM-RNA structures at intermediate 2: (i) c1, the dominant cluster ( 86.5%), an essentially non-specific single residue-pair contact (KK-loop 315 $\leftrightarrow$ RNA 26); (ii) c2, minority pose ( 1.2%) and the most extensive RRM-RNA structure found – RRM N-terminus/core (280–290, 328–338, 362–368) and KK-loop (316) together wrap the full loop (13, 14, 16–18), the bulge (24), and the stem, though not in the canonical native footprint. (**E**) Representative RRM-RGG-RNA structures at intermediate 1: (i) c1, the dominant cluster (28.8%), in which the RGG tail alone (383–388) grips the stem/bulge (nucleotides 1, 2, 22–28) with the RRM core fully disengaged; (ii) c2 (25.5%), the most multivalent pose in the dataset, with RRM N-terminus/KK-loop (280–321) and nearly the entire RGG tail (371–388) sandwiching the RNA across loop and stem (nucleotides 2–27). (**F**) Representative RRM-RGG-RNA structures at intermediate 2: (i) c1, the dominant cluster ( 12.3%), with RRM (285–340) and RGG (371–386) both engaging the stem/bulge (1–5, 21–28) while leaving the loop (11–17) untouched. (ii) c3 ( 9.8%), in which RRM N-terminus/KK-loop (280–315) and RGG (380–388) jointly read out the loop (11–16, 18).

(10) Rahimi, K.; Piaggi, P. M.; Zerze, G. H. Comparison of On-the-Fly Probability Enhanced Sampling and Parallel Tempering Combined with Metadynamics for Atomistic

Simulations of RNA Tetraloop Folding. *The Journal of Physical Chemistry B* **2023**, *127*, 4722–4732.

(11) Kong, A.; Liu, J. S.; Wong, W. H. Sequential imputations and Bayesian missing data problems. *Journal of the American statistical association* **1994**, *89*, 278–288.

(12) Bottaro, S.; Bussi, G.; Pinamonti, G.; Reißer, S.; Boomsma, W.; Lindorff-Larsen, K. Barnaba: software for analysis of nucleic acid structures and trajectories. *Rna* **2019**, *25*, 219–231.

(13) Daura, X.; Gademann, K.; Jaun, B.; Seebach, D.; Van Gunsteren, W. F.; Mark, A. E. Peptide folding: when simulation meets experiment. *Angewandte Chemie International Edition* **1999**, *38*, 236–240.
